# Towards routine telomere-to-telomere plant genomes from Oxford Nanopore Q20+ reads

**DOI:** 10.64898/2026.12.10.772844

**Authors:** José J. De Vega, Marek Glombik

## Abstract

Plant genomes are often large, rich in repeats, and polyploid. As a result, telomere-to-telomere (T2T) plant genomes are typically assembled using PacBio HiFi reads, Hi-C reads and/or ultra-long Oxford Nanopore (ONT) reads, which together provide the accuracy and read length needed to resolve repeats and phase haplotypes. Q20+ ONT reads could offer both accuracy and read length in a single dataset, but evidence that ONT reads alone can assemble T2T plant genomes remains anecdotal. To identify the factors that govern assembly completeness and contiguity, we screened 3,163 public angiosperm ONT BioSamples and assembled 221 samples from 138 species. Complete assemblies required Q20+ reads (R10 chemistry). The number of missing k-mers depended on read accuracy (better above Q30) and genome repeat content, rather than sequencing depth. At roughly 20–25-fold depth per haplotype, reads 30–100 kb long assembled most chromosome arms but offered only an even chance of recovering half the genome as T2T chromosomes. Heterozygous genomes particularly required about 10-fold depth in reads at least 100 kb long. Splitting the longest reads while maintaining constant depth yielded fewer T2T chromosomes, but not fewer chromosome arms. This loss was proportional to the depth removed, not to a read-length threshold, indicating that depth in long reads matters more than extreme read length. Repeat-rich genomes required more of every resource, and the assembler’s coverage model did not fit one in five tested libraries with Q20+ reads. Thus, Q20+ ONT reads alone can assemble plant chromosomes from telomere to telomere from standard rather than ultra-long libraries, although few public plant libraries yet reach the depth required.

## Background

Telomere-to-telomere (T2T) assemblies, where each chromosome is represented by a single sequence spanning both telomeres, are becoming the standard for reference genomes (Nurk et al. 2022; Garg et al. 2024; Li and Durbin 2024). The first truly complete human genome combined two technologies: accurate (above Q30) PacBio HiFi reads of 15–25 kb built the assembly graph, and ultra-long ONT reads of more than 100 kb resolved the repeats where it broke (Nurk et al. 2022; Rautiainen et al. 2023). Large reference-genome programmes have settled on a similar default: HiFi reads for accurate contigs and Hi-C contacts to join them into chromosomes, as in the Darwin Tree of Life and the European Reference Genome Atlas (Blaxter et al. 2022; Mc Cartney et al. 2024; Howard et al. 2025). Notably, Hi-C orders and orients contigs but does not fill the gaps between them, so a chromosome-scale scaffold is not necessarily a T2T chromosome.

The biology of plant genomes makes complete assembly harder than for human and other mammalian genomes. Angiosperm genome sizes vary more than 2,000-fold (Pellicer and Leitch 2020), and plant genomes are shaped by recurrent polyploidy and bursts of transposable element amplification. They are purged slowly, so plant genomes tend to be large, repeat-rich, polyploid, or highly heterozygous (Wendel et al. 2016; Kress et al. 2022). Furthermore, plant centromeric satellite arrays and rDNA clusters can span megabases (Naish et al. 2021; Fultz et al. 2023), far beyond any HiFi read. As a result, most plant “platinum-level” assemblies to date have combined HiFi with Hi-C and often ultra-long ONT reads too (Garg et al. 2024).

Accurate ONT reads could change this. R10.4.1 flow cells with Kit 14 chemistry, generally available since 2023, produce simplex reads above Q20, often averaging around Q30 (Sereika et al. 2022). Unlike HiFi reads, ONT reads can be as long as the DNA fragments in the library sequenced, so a standard ONT library also carries a tail of longer reads, usually beyond 100 kb. Our hypothesis is that, under certain parameters, Q20+ ONT reads from a single dataset can be accurate enough to build contigs and long enough to join them across the repeats where assemblies typically break. In human genomes, ONT-only assemblies reached near-T2T quality first with ultra-long reads combined with duplex reads, error correction or Pore-C phasing (Koren et al. 2024; Gross et al. 2026; Stanojević et al. 2026), and hifiasm (ONT) now does so from standard simplex reads (Cheng et al. 2026; Lok et al. 2026). Simplex reads alone, without an ultra-long library, error correction or Pore-C, also resulted in a near-T2T Sumatran tiger genome (Dean et al. 2026).

For plants, the evidence for assemblies from ONT reads alone is anecdotal. Duplex and ultra-long reads assembled 5 of the 12 tomato chromosomes and 2 of the 10 maize chromosomes as single T2T contigs (Koren et al. 2024), and ultra-long simplex reads assembled 3 of the 5 *Arabidopsis* chromosomes (Cheng et al. 2026). From standard R10.4.1 simplex reads, hifiasm (ONT) assembled *Arabidopsis* into five contigs, one per chromosome and three of them T2T (Martin et al. 2024); flax into 18 contigs (contig N50: 33.3 Mb), with 12 of its 15 chromosomes as single T2T contigs (Pushkova et al. 2026); the 1.2 Gb sea buckthorn genome into 13 contigs for its 12 chromosomes, 11 of them with telomeres at both ends (Arkhipov et al. 2026); and both haplotypes of a heterozygous eucalypt with 10 and 9 of its 11 chromosomes T2T (McMaster and Jones 2026). All these results support the idea that simplex reads alone are a possible venue.

Studies of what makes ONT-only assembly succeed exist for other eukaryotes, but not for plants. Single-species studies have set the coverage and read filtering for T2T fungal assemblies (Ivankina et al. 2026) and compared R10.4.1 with HiFi reads for phasing nematode and other animal genomes (Guiglielmoni and Schiffer 2024). ONT and short reads together assembled 183 drosophilid genomes at about US$150 each (Kim et al. 2024); and a survey of 6,750 public plant and animal assemblies, made before Q20+ ONT reads were common, found plant assemblies with HiFi reads about five times more contiguous than those with other long reads (Hotaling et al. 2023).

How well plant ONT data assemble, and which data and genome properties determine the outcome, remain unknown. Read accuracy, depth, read length, haplotype composition, and repeat content are likely to be important factors. Here, we screened 5,321 public ONT runs from 3,163 angiosperm BioSamples and assembled 221 BioSamples (138 species) with hifiasm (ONT), the de facto standard assembler. We did not benchmark other assemblers, such as Verkko, which can produce diploid T2T assemblies and, from standard ONT reads alone, assembled far fewer T2T chromosomes than hifiasm (Rautiainen et al. 2023; Cheng et al. 2026). We asked which factors determine assembly completeness and contiguity, defined as the fraction of the genome assembled into chromosome arms or T2T chromosomes. We directly tested the effect of read length by splitting the longest reads while keeping depth constant, and examined where assemblies break. Whether a plant genome can be assembled from ONT reads alone was predictable from read accuracy, depth of reads in defined length ranges, and haplotype composition. The remaining failures point to specific targets: depth of very long reads, the biology of genomes with long repeats, and limitations in the assembler’s coverage modelling for certain niche cases. Together, these findings outline practical guidance for T2T plant genome assembly from ONT reads alone, offering an alternative to the HiFi and Hi-C default.

## Results

### Evolution over time of the ONT metrics

We screened 5,321 public ONT runs from 3,163 angiosperm BioSamples, out of all those released up to September 2026 with at least 1 Gb of sequence and library source “genomic” (Table S1); 2,064 were first released since January 2024. Q20+ reads, defined as those with a mean quality above Q20, became common only in 2026 (Fig. 1). The share of BioSamples with most of their bases in Q20+ reads was 2% before 2024, 3% in 2024 and 6% in 2025, and rose to 22% in 2026, peaking at 30% in the second quarter (Fig. 1A). The fall in the third quarter came from three large BioProjects without Q20+ reads (119 BioSamples); counted per BioProject, the share rose from 16% to 20% and 29% over the first three quarters of 2026. Measured in bases, adoption lagged further; half of the overall Q20+ bases were released after January 2026 (green dot, Fig. 1B). Q20+ reads represented 9% of the sequencing output examined released since January 2024, but accounted for 17% of the bases released in 2026. Read length did not increase as accuracy improved (Fig. 1C). The median mean read length remained between 6 and 15 kb in every quarter. After leaving out 204 BioSamples whose read-length distributions were consistent with length filtering or size selection before deposit, only 29 of the remaining 1,860 BioSamples (1.6%) had mean reads longer than 50 kb. 491 BioSamples (168 species) with more than 1 Gb in Q20+ reads had shorter reads than the others (median 7.8 and 12.4 kb). Only 191 BioSamples (92 species) reached 20-fold Q20 depth per haploid genome (Fig. 1D), but their number increased from 12 before 2024 to 83 between January and September 2026.

**Fig. 1.**
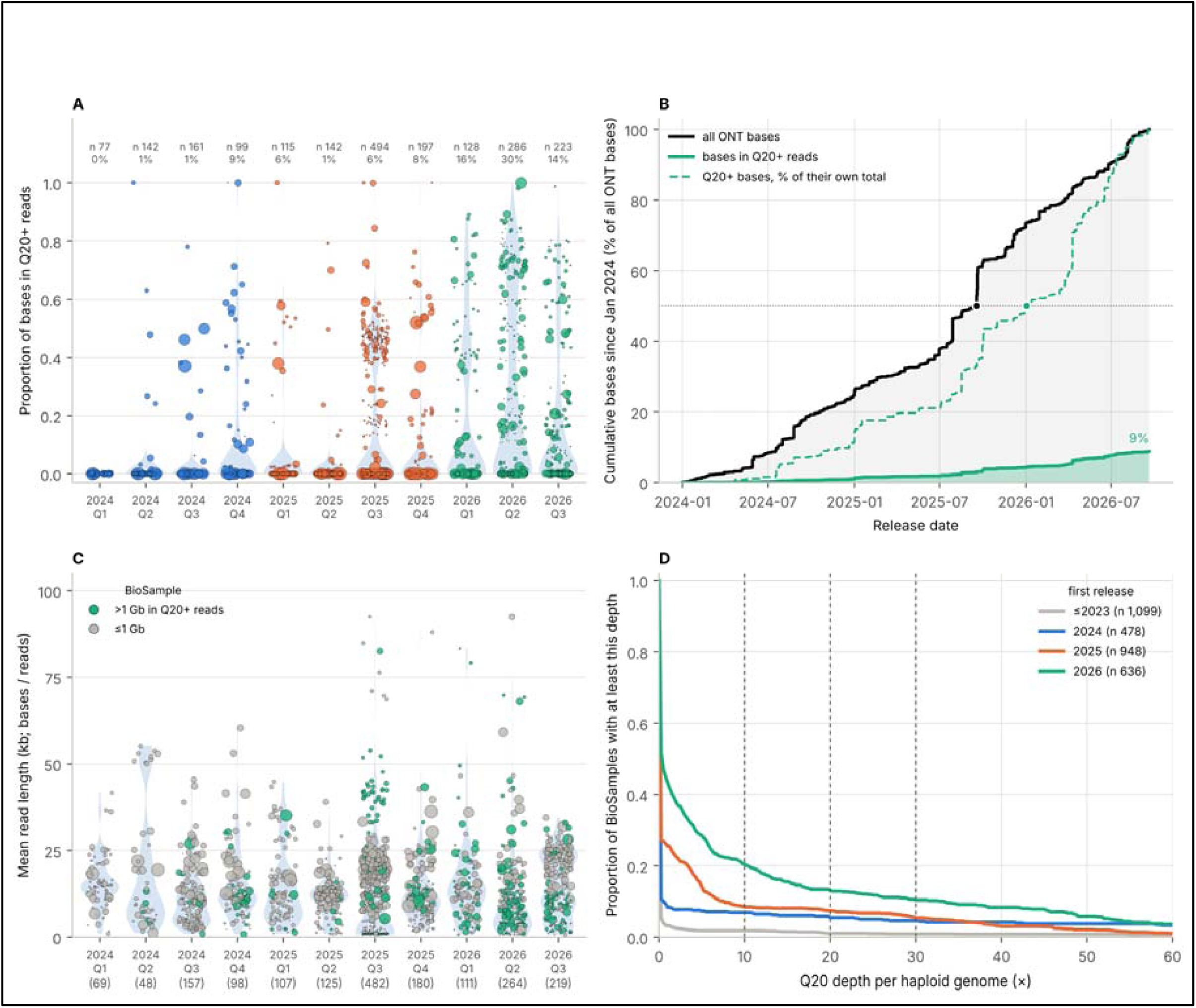
Q20+ chemistry has only recently become common in public plant ONT data. (A–C) The 2,064 BioSamples first released since January 2024. (A) Proportion of bases in Q20+ reads per BioSample by quarter of first release. Each dot represents a BioSample, coloured by year of release, with dot area proportional to its total size. Numbers above each quarter indicate the number of BioSamples and the percentage with more than half of their bases in Q20+ reads. (B) Cumulative bases released in the screened set since January 2024 (baseline) as a percentage of all ONT bases released in the studied period (black) and of bases in Q20+ reads (green); dashed, Q20+ bases as a percentage of their own total. (C) Mean read length (kilobases) per BioSample by quarter of first release, for the 1,860 BioSamples without a length-filtered read distribution (204 left out; Methods); green, 491 BioSamples with more than 1 Gb in Q20+ reads; numbers in brackets, BioSamples per quarter. (D) Screen of 3,163 angiosperm BioSamples (5,321 public ONT runs). Proportion of BioSamples with at least a given Q20 depth per haploid genome, by year of first release (all 3,163 BioSamples); dashed lines, 10-, 20- and 30-fold. The depth is the total Q20+ bases divided by the haploid genome size, for reads of any length, and so is an upper bound on the per-haplotype depth in long reads; 13% of the BioSamples first released in 2026 reached 20-fold.

### Completeness of the assemblies

We sourced public data from 221 BioSamples across 138 species, selected based on mean read length, Q20+ total content, or genome complexity (see Methods), plus a random selection of libraries from 2025 and 2026 outside these criteria. We assembled them with hifiasm and scored each assembly’s completeness with Merqury as the proportion of the library’s own solid k-mers found in its combined assembled haplotypes (Table S2). The BioSamples fell into two groups, with 0–2.5% or at least 4.7% of their bases in Q20+ reads, which we labelled R9 and R10 chemistry; the label is inferred from read accuracy, as SRA metadata rarely record the flow cell, kit or basecaller. Completeness followed chemistry (Fig. 2). The 84 R9-chemistry BioSamples (62 species) had a median completeness of 3%, while the 137 R10-chemistry BioSamples (83 species) had a median completeness of 97.6%, with 96% of the BioSamples reaching 90% completeness.

**Fig. 2.**
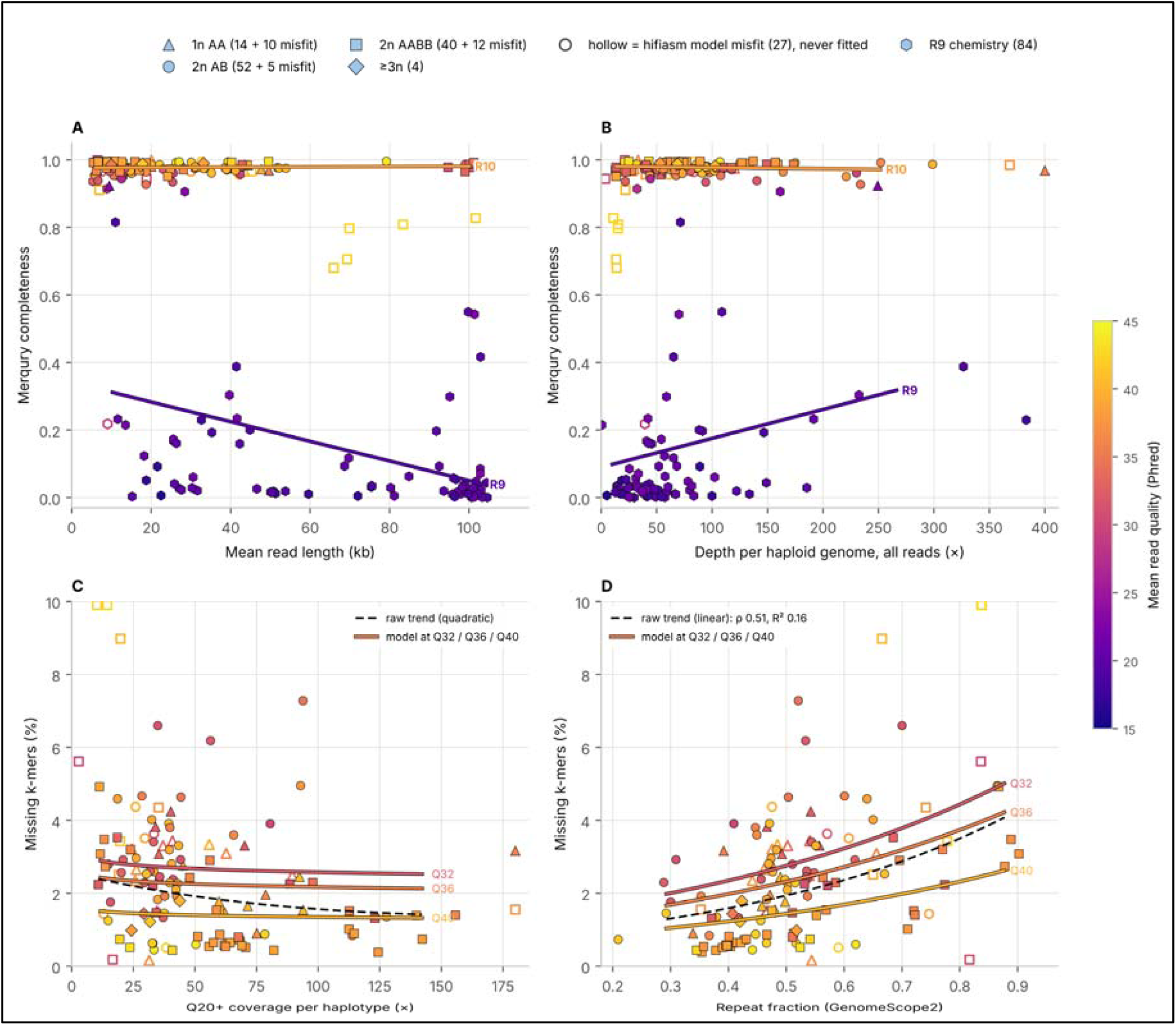
Completeness needs R10-chemistry reads; read quality and repeats set the last few per cent of completeness. BioSamples’ haplotype composition inferred from its k-mer spectrum and hifiasm’s k-mer peaks: “1n AA” for homozygous genomes, “2n AB” for heterozygous diploids, “2n AABB” for homozygous genomes with two diverged copies of much of the genome, such as the subgenomes of an allopolyploid or old duplications), and “≥3n” for three or more haplotypes. (A) Merqury completeness against mean read length for 221 assembled BioSamples (137 R10 and 84 R9); lines: linear fits for R9 and R10 chemistry (R² 0.16 and 0.01). (B) Completeness against all-reads sequencing depth per haploid genome; BioSamples above 400-fold drawn at 400; lines: linear fits for R9 and R10 chemistry (R² 0.05 and 0.02), hifiasm misfits excluded. (C) Missing k-mers against Q20+ coverage per haplotype for the 128 R10-chemistry BioSamples with completeness ≥80% (104 with a consistent hifiasm model, modelled; 24 misfits, hollow, not modelled); values above 10% or 180-fold drawn at the edge; dashed: species-weighted quadratic fit (ρ = −0.32, R² 0.04; as repeat-rich genomes had less coverage); solid: model at mean read quality Q32, Q36 and Q40, repeat fraction at its median (coverage −4% per doubling, p = 0.54; R² 0.49). (D) Missing k-mers against repeat fraction (from GenomeScope2) for the same 128 BioSamples; dashed: species-weighted linear fit (ρ = 0.51, R² 0.16); solid: model at Q32, Q36 and Q40, coverage at its median (+17% per +0.1 of repeat fraction, p < 0.001, at every read quality).

Neither read length nor library size drove the observed completeness. Completeness did not correlate with mean read length in R10-chemistry BioSamples (ρ = −0.14, p = 0.12; Fig. 2A), and longer reads went with lower completeness in R9-chemistry BioSamples (ρ = −0.40, p < 0.001). Leaving out the 27 R10-chemistry BioSamples with a misfitting hifiasm coverage model (see below), depth did not predict completeness either (110 BioSamples; ρ = −0.01, p = 0.93; Fig. 2B). R9-chemistry BioSamples remained incomplete at any depth, with a median of 9% completeness for the 39 BioSamples with at least 50-fold depth per haploid genome (Fig. 2B). Exceptionally, six R9-chemistry BioSamples exceeded 80% completeness (Fig. 2A, 2B). In some of these, we observed that bases were accurate (mean base quality Q28–34, as the arithmetic mean of base Phred scores, which is higher than the error-probability mean used to define Q20+ reads), suggesting some form of error correction, although few reads passed Q20. These observations were further supported by comparing their effect on the size of the generated assembly: the first haplotype generated by hifiasm spanned ∼3% of the expected haploid genome size across R9-chemistry BioSamples, but ∼102% across R10-chemistry BioSamples (Fig. S1A). Because Merqury counts read k-mers, including recurrent errors in less accurate reads, the completeness of R9-chemistry assemblies is better judged by this size ratio. While we expect completeness to collapse below a certain Q20 coverage (sequencing depth) threshold, this lies below the coverage of any of the BioSamples we used (all had at least 11-fold Q20+ coverage per haplotype; Fig. 2B) or below the typical ONT flowcell output.

We grouped BioSamples by haplotype composition, inferred for each library from its k-mer spectrum and hifiasm’s k-mer peaks rather than from the species’ known ploidy and labelled them as 1n AA for homozygous genomes, 2n AB for heterozygous diploids, 2n AABB for homozygous genomes with two diverged copies of much of the genome, such as the subgenomes of an allopolyploid or old duplications (e.g. maize), and ≥3n for three or more haplotypes.

We focus on the high-quality BioSamples to examine completeness in detail (Fig. 2C, D): between 0.4 and 7.3% of k-mers were missing (median 1.9%) in the 104 R10-chemistry BioSamples (61 species) with a consistent hifiasm model, all with a completeness ≥ 80%; the figure also shows the 24 misfits with a completeness ≥ 80%, which were not modelled (three *Dendrobium* misfits fell below 80%). We found that missing k-mers (read k-mers absent from the assemblies) depended on read quality and genome repeat content, not sequencing depth (Fig. 2C, D). In a species-weighted model, each one-unit increase in mean read quality reduced the proportion of missing k-mers by a relative 1% at Q32 and 15% at Q40 (p < 0.001; Fig. 2C). Analogously, each 0.1 increase in genome repeat fraction increased the proportion of missing k-mers by 17% (p < 0.001; Fig. 2D). Repeat-rich genomes still assembled to full size (Fig. S1B), and the repeat effect was the same across haplotype compositions from its k-mer spectrum (Fig. S1C). Although read length did not determine completeness, it reduced the number of remaining missing k-mers after accounting for repeat content: doubling the mean read length reduced missing k-mers by 16% (p < 0.001), left the read-quality effect unchanged, and increased R² to 0.55 (Fig. S1D). Changes in Q20+ coverage had little effect on missing k-mers and were negatively correlated (ρ = −0.32) only because repeat-rich genomes had lower coverage (Fig. S1E), as repeat-rich genomes tend to be larger. Because Merqury scores an assembly against its own reads, completeness can be high for small assemblies from shallow or pre-corrected reads (Fig. S1F).

Hifiasm’s coverage modelling was poorly fitted (that is, it did not match the reads) in 27 of the 131 R10-chemistry BioSamples (∼20.6%), and these misfits included most of the failed assemblies among BioSamples with otherwise high-quality sequencing. This was most common in repeat-rich genomes and in genomes that it called homozygous (Fig. S2A–C). These misfits, which were excluded from all previous models, either resulted in near-total failures (14) or in assemblies that built chromosome arms but few T2T chromosomes (Fig. S2D), which we suspect reflect incorrectly separated haplotypes. Manually setting the “--hom-cov” parameter to the read coverage in all 27 misfits changed the fraction of the genome in T2T chromosomes very little (−0.02 to +0.10) and the fraction of chromosome arms assembled by −0.05 to +0.05 (median 0.00). Assembling the nine misfits called homozygous (1n AA) without purging duplicated haplotigs (“-l0”) also had little effect, changing these fractions by −0.16 to +0.11 and −0.16 to +0.01 (medians 0.00; Fig. S2E). In summary, specifying the correct coverage for hifiasm, or turning off purging for those called homozygous, did not recover the assemblies, so the misfit marks these failures rather than causing them through a wrong parameter. Setting “--dual-scaf” left completeness unchanged in all 167 assemblies, because it only joins contigs with gaps of ambiguous (N) bases (Fig. S2F); all contiguity results below use the default assemblies, so T2T chromosomes contain no gaps.

### Contiguity of the assemblies

We measured contiguity as the proportion of assembly bases in sequences capped by telomeres, either as telomere-to-centromere chromosome arms (sequences with at least one telomeric end, so T2T chromosomes are included), or as T2T chromosomes (sequences with telomeric ends at both ends). A single break inside a T2T chromosome leaves two arms, so the fraction in arms falls only when a sequence loses both telomeres. After excluding the 27 of 131 assemblies with misfitted hifiasm models (see previous section), the remaining 104 BioSamples (61 species) had a median of ∼86% of assembly content in chromosomal arms and ∼51% in T2T chromosomes. In the 27 misfits, these proportions were 18% and 0%, respectively (Table S2). To assess the value of the longest reads within standard libraries, we divided Q20 depth per haplotype into two non-overlapping read-length bands: 30–100 kb and at least 100 kb (Fig. 3).

**Fig. 3.**
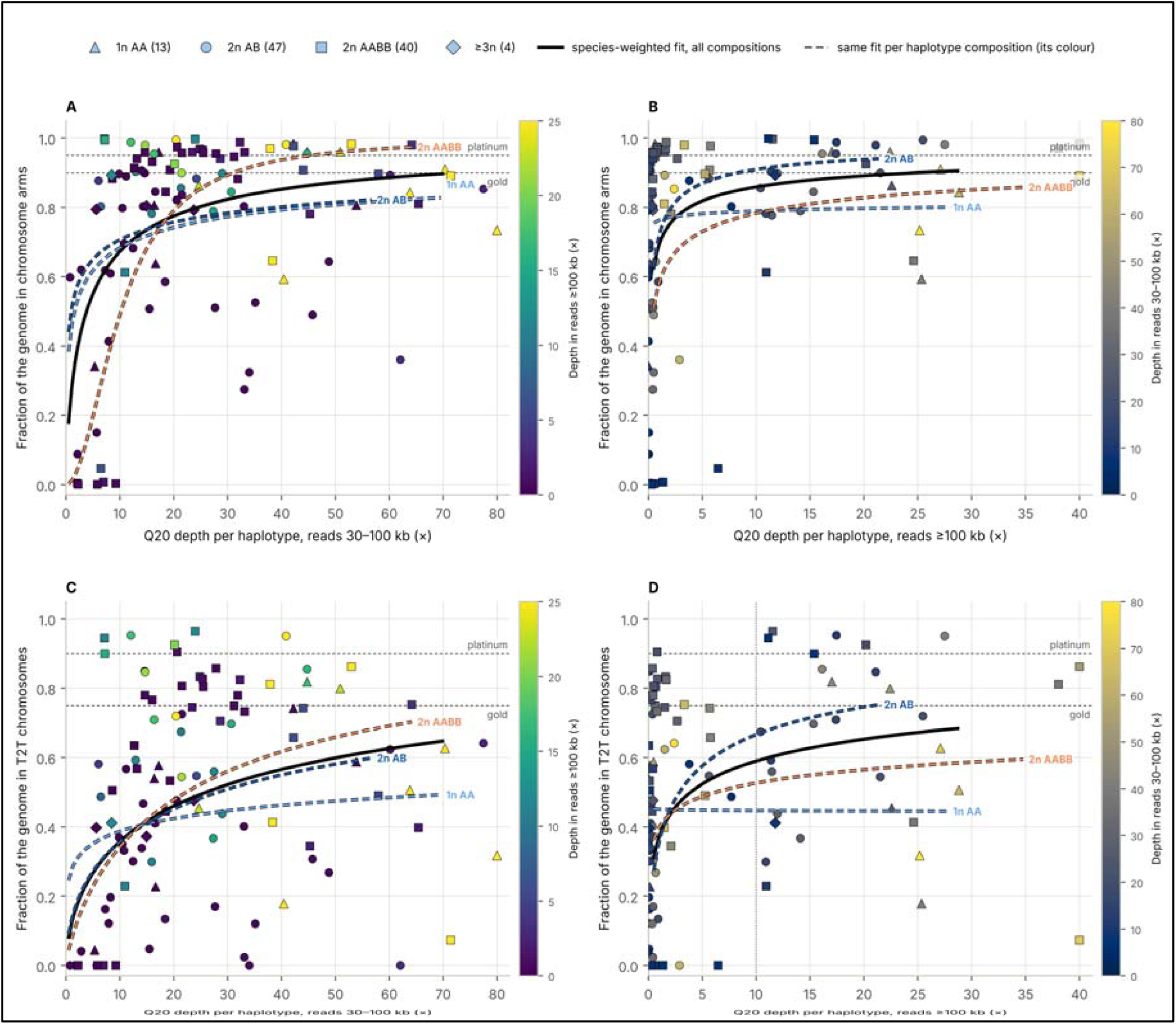
The fractions in chromosome arms and T2T chromosomes rise with depth in 30–100 kb reads; most platinum assemblies also had deep coverage in reads above 100 kb. (A, B) Fraction of the genome in chromosome arms (sequences with at least one telomeric end, T2T chromosomes included) plotted against Q20 depth per haplotype in reads 30–100 kb (A; coloured by depth in reads ≥100 kb) and in reads ≥100 kb (B; coloured by depth in reads 30–100 kb), in 104 R10-chemistry BioSamples. Gold and platinum levels correspond to 0.9 and 0.95 of the genome in chromosome arms. Curves show species-weighted fractional-logit fits on log2 depth. (C, D) Fraction of the genome in T2T chromosomes (sequences with telomeric ends at both ends). Curves show species-weighted fits, as above. Gold and platinum levels correspond to 0.75 and 0.9 of the genome in T2T chromosomes. Values outside the axis range are shown at the edge.

The fraction in chromosomal arms rose with depth in 30–100 kb reads (ρ = 0.29, p = 0.003; Fig. 3A). In a species-weighted logistic model, a BioSample had an approximately 64% chance of assembling 80% of its content into chromosomal arms at 20-fold depth in 30–100 kb reads. Reads ≥ 100 kb were not required for assembly into chromosomal arms: 9 of the 27 BioSamples with at least 95% of their assembly content in chromosomal arms had less than 1-fold depth in reads ≥ 100 kb, although seven of those samples were from the same species, teff (Fig. 3B). Depth in reads ≥ 100 kb was more strongly correlated with the fraction in arms (ρ = 0.42); the two depths rise together across libraries, and we separate their contributions below (Fig. 4E, F; Fig. S3).

**Fig. 4.**
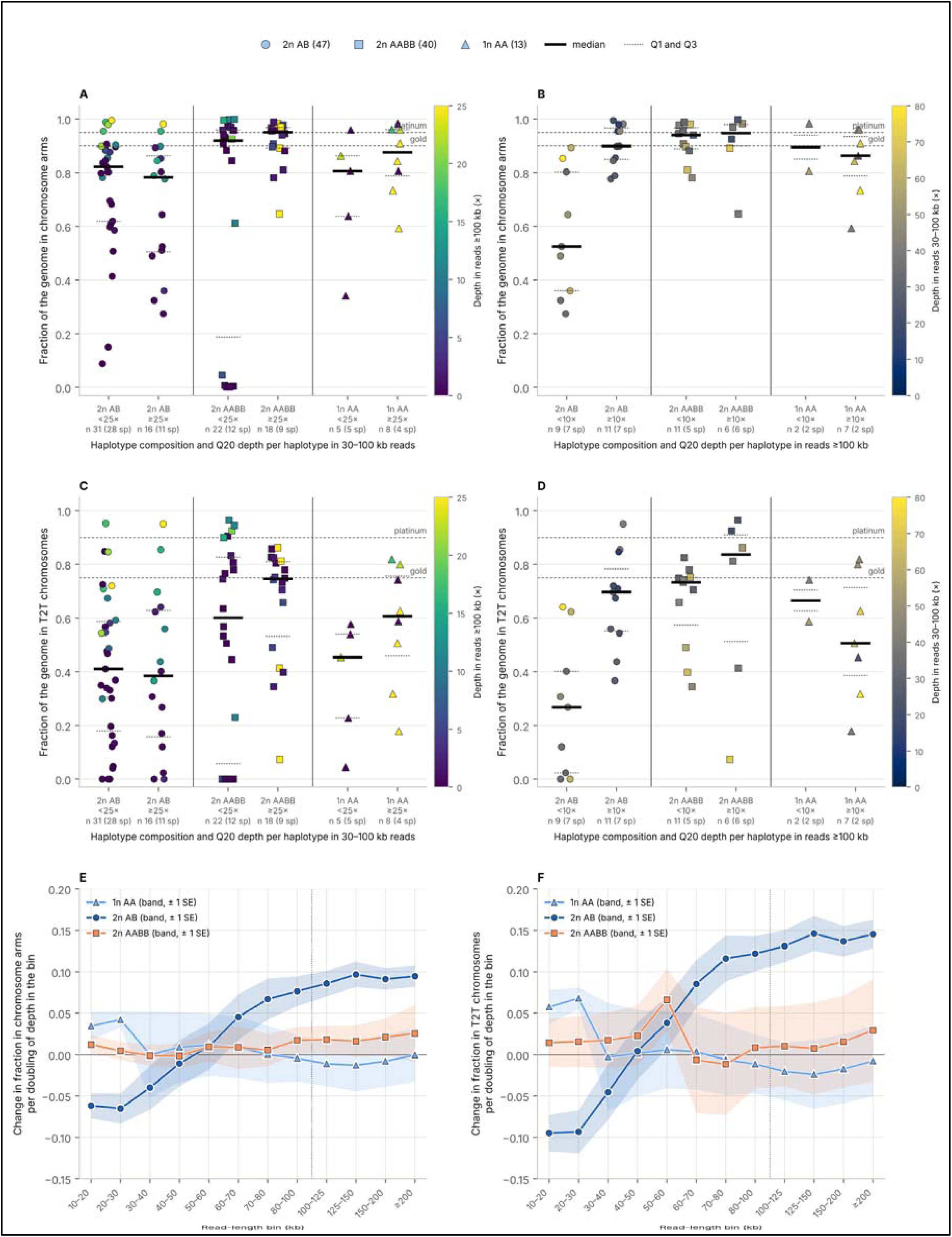
Across BioSamples, 2n AABB genomes gained T2T chromosomes with depth in 30–100 kb reads, and 2n AB genomes with depth in reads ≥ **100 kb.** Fraction of the genome in chromosome arms (A, B) and T2T chromosomes (C, D), by haplotype composition and depth, in 104 R10-chemistry BioSamples from 61 species. (A, C) Samples are split at 25-fold Q20 depth per haplotype in 30–100 kb reads and coloured by depth in reads ≥100 kb. (B, D) Samples are split at 10-fold depth in reads ≥100 kb and coloured by depth in 30–100 kb reads. B and D include only the 46 BioSamples with at least 30-fold depth in reads ≥30 kb. Medians are of BioSamples, not species. Dashed lines mark the gold and platinum levels (fractions of 0.9 and 0.95 for chromosome arms, and 0.75 and 0.9 for T2T chromosomes), as in Fig. 3. (E, F) Change in the fraction of the genome in chromosome arms (E) and T2T chromosomes (F) per doubling of Q20 depth per haplotype across read-length bins, modelled by haplotype composition (104 BioSamples). Each slope comes from a two-step model: a species-weighted fractional-logit model of the fraction on log2 depth in all other reads, followed by a species-weighted least-squares regression of its residual on log2 depth in the bin.

Assembling T2T chromosomes required more depth than chromosome arms. The chance of reaching 50% T2T chromosome content was even at about 25-fold depth in 30–100 kb reads and 60% at 40-fold (ρ = 0.31; Fig. 3C). Platinum assemblies (90% T2T chromosome content) mostly had deep coverage in reads ≥ 100 kb: five of the six BioSamples with at least 90% T2T content had more than 10-fold depth in reads ≥ 100 kb (Fig. 3D). In contrast, 9 of the 24 assemblies with at least 75% T2T content (gold or above) had less than 1-fold depth in reads ≥ 100 kb (Fig. 3D).

### The value of depth and of very long reads depends on the haplotype composition

We further examined how the benefit of longer reads varied across haplotype compositions. In heterozygous diploids (2n AB), the fraction of the genome assembled in T2T chromosomes increased from 36% at 1-fold coverage with reads ≥ 100 kb to 75% at 20-fold coverage with the same reads. By comparison, it increased slightly from 40% to 56% in 2n AABB genomes and remained unchanged at 45% in 1n AA genomes (Fig. 3D). The fraction of the genome assembled in arms followed the same pattern: only 1 of 27 heterozygous (2n AB) BioSamples with less than 1-fold coverage by reads ≥ 100 kb reached the gold level (90% of its assembly in arms), compared with 7 of 14 BioSamples with at least 10-fold coverage by the same reads (Fig. 3B).

We examined how the depth of reads in the 30–100 kb range and reads ≥ 100 kb affected the assembly of chromosomal arms and T2T chromosomes across different haplotype compositions (Fig. 4). For chromosomal-arm assembly, 30–100 kb read depth mattered in 2n AABB genomes: below 25-fold, 6 of 22 genomes had almost no arms (Fig. 4A). These 6 BioSamples had the lowest Q20+ coverage per haplotype among the 2n AABB BioSamples (11–14-fold, and 24-fold for one) and were among the largest and most repeat-rich genomes (1.8–4.3 Gb, 77–90% repeats). In the other haplotype compositions, 30–100 kb read depth had little effect: the median arm fraction remained unchanged in heterozygous diploid (2n AB) genomes (82% and 78%) and increased only slightly in 1n AA genomes (81% and 88%). However, for T2T chromosome assembly, reaching at least 25-fold depth in 30–100 kb reads increased the fraction of T2T chromosomes from 60% to 75% in 2n AABB genomes and from 45% to 61% in 1n AA genomes, but had no effect in heterozygous diploid (2n AB) genomes (41% and 38%; Fig. 4C). Notably, reads ≥ 100 kb showed the opposite pattern: reaching 10-fold depth in these reads increased the fraction of assembled chromosomal arms from 53% to 90% in 2n AB genomes, whereas 2n AABB genomes already had 94% of the assembly in arms without these reads, increasing only to 95% with them (Fig. 4B). The fraction did not improve in 1n AA genomes either (90% and 86%). Similarly, depth in reads ≥ 100 kb substantially increased the fraction of the assembly in T2T chromosomes in 2n AB genomes, from 27% to 70% (Fig. 4D), but had a smaller effect in 2n AABB genomes (73% to 84%) and none in 1n AA genomes (66% to 51%). These comparisons are medians of BioSamples rather than species, and several groups hold only two species (Fig. 4B, D).

Across BioSamples, the benefit of very long reads was concentrated in heterozygous diploid (2n AB) genomes (Fig. 4E, F). We modelled how the proportion of genomic content assembled into arms and T2T chromosomes changed with depth in each read-length bin (Fig. 4E, F). In 2n AB genomes, the 95% confidence interval was above zero from the 70–80 kb bin onward for arms (0.07–0.10 per doubling) and from the 60–70 kb bin onward for T2T chromosomes (0.09–0.15). In the same genomes, depth in reads of 10–30 kb was associated with lower fractions, which suggests that the bins partly capture differences between library types rather than depth alone. In 2n AABB genomes, no read-length bin differed from zero. In 1n AA genomes, only the two bins below 30 kb showed differences, with small gains (0.03–0.07; 13 BioSamples across 8 species; Fig. 4E, F). Across all BioSamples, the gain from read length was significant from the 80–100 kb bin onward (0.04–0.08 per doubling for arms and 0.06–0.11 for T2T chromosomes). After accounting for depth in 30–100 kb reads, each doubling of depth in reads of at least 100 kb increased the fraction of T2T chromosomes assembled by 0.048 (p = 0.007) and the arm fraction by 0.031 (p = 0.002). However, these benefits were concentrated in the heterozygous diploid (2n AB) genomes tested (+0.080 and +0.053; 2n AABB +0.004 and +0.003; Fig. S3A, B). For read lengths above 80 kb, we could not distinguish the benefit of, for example, 100 kb reads from that of 200 kb reads (Fig. S4).

### Splitting long reads at constant depth

Because depth and read length varied together across BioSamples, we designed an experiment to test the effects of read length directly (Fig. 5). We selected 12 libraries (10 species) whose assemblies had at least 0.8 of the genome in T2T chromosomes, and reads longer than a given cap were split without losing any base in order to keep the coverage constant, then reassembled. One experiment cut each read over the cap into equal pieces (caps of 150, 125, 100, 75, 50 and 25 kb; nine libraries) and the other halved each read over the cap repeatedly (caps of 100, 80, 60 and 40 kb; six libraries); in both experiments, every piece was longer than half the cap. Three libraries were split both ways, giving 15 runs and 78 capped assemblies, each compared with the uncapped assembly of the same run.

**Fig. 5.**
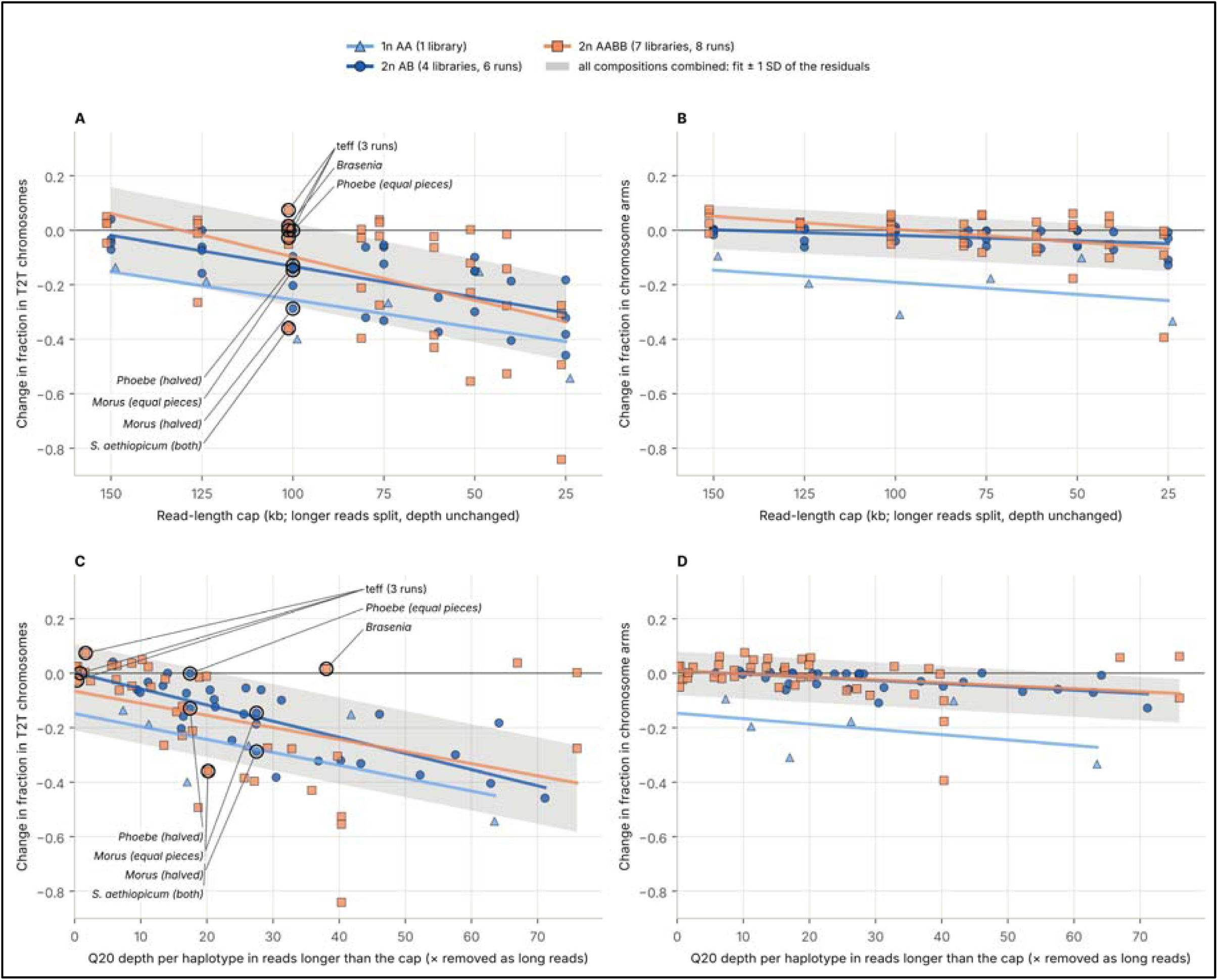
Splitting long reads at constant depth reduces the fraction of the assembly in T2T chromosomes but not in chromosomal arms. Reads longer than a given cap were split into pieces keeping coverage constant and reassembled. (A, B) The fraction of the genome assembled in T2T chromosomes fell as the cap shortened, while chromosome arms barely changed: change in the fraction of the genome in T2T chromosomes (A) and in chromosome arms (B) against the cap, relative to the uncapped assembly of the same run. (C, D) The loss of T2T chromosomes follows the depth of reads longer than the cap, and chromosome arms are lost only when much depth is cut: the same changes against the Q20 depth per haplotype for reads longer than the cap. Fractions are expressed in bp in T2T chromosomes or chromosome arms over the bp of the uncapped assembly. Lines: ordinary least-squares fit per haplotype composition.

T2T chromosomes were lost as the cap shortened in 14 of the 15 runs (p = 0.001; Fig. 5A). The median fraction of the genome in T2T chromosomes fell by ∼10% (−0.10) at a 100 kb cap and by ∼15% (−0.15) at a 50 kb cap, and by almost 40% (−0.38) when the reads were shorter than 25 kb. The loss happened steadily rather than starting at a particular length, and was similar in 2n AB and 2n AABB genomes and largest in the single 1n AA library. The fraction assembled in chromosomal arms barely changed (Fig. 5B): their median change stayed between −0.04 and +0.01 down to a 40 kb cap and four of the nine libraries lost at most ∼3% of the fraction in arms when all reads were shorter than 25 kb. The exception was the 1n AA library, which lost about 0.1–0.3 of the genome in arms at every cap.

Expressing each data point as the “depth it removed” allowed us to connect the experiment with the comparison across BioSamples (Fig. 5C, D). No bases are removed: this depth is moved from reads longer than the cap into shorter pieces. Imposing the 100 kb cap removed reads ≥ 100 kb, which, as seen before, facilitated the assembly of T2T chromosomes (Fig. 4B, D; Fig. S3A, B). Across the 15 runs, the fraction of the genome in T2T chromosomes declined as Q20 depth per haplotype was moved out of reads longer than the cap (p < 0.001), by a median of ∼9% (0.09) per 10-fold depth removed (Fig. 5C). By contrast, the fraction in chromosome arms declined by only ∼1% (0.01, p = 0.001). The reduction in the fraction of T2T chromosomes was similar in 2n AABB and 2n AB genomes, although across BioSamples reads ≥ 100 kb had shown a gain only in 2n AB genomes (Fig. 4D). Because splitting moves depth into 30–100 kb reads, these 2n AABB genomes lost T2T chromosomes even as their depth in 30–100 kb reads rose.

A cap of a given length removes different amounts of long-read depth from different libraries. The teff runs had almost no reads over 100 kb, so the 100 kb cap removed only 0.4–1.7-fold depth, compared with 11–38-fold in the other runs. Depth removed accounted for some differences between libraries at the same cap: at 100 kb, the teff runs changed by −0.03 to +0.07, while eight of the nine runs with 16–28-fold depth removed lost 0.10–0.40. However, depth removed did not explain all the observations: *Brasenia schreberi* lost nothing despite 38-fold depth removed, and *Morus mongolica* lost 0.15 when its reads were split into equal pieces but 0.29 when they were halved, despite the same depth being removed. Of the three libraries split both ways, halving also cost more in *Phoebe zhennan* (−0.13, against 0.00 for equal pieces), whereas *Solanum aethiopicum* lost 0.36 in both.

### Genome complexity and what breaks

Beyond depth and read length, some genomes were more difficult to assemble (Fig. 6A). We compared the fraction of each of the 131 R10-chemistry BioSamples (82 species) in T2T chromosomes with the fraction predicted from its Q20 depth per haplotype in 30–100 kb reads and reads of at least 100 kb, using a species-weighted model fitted to the 104 BioSamples with a consistent hifiasm model. The difference between the observed and expected fractions in T2T chromosomes decreased with genome repeat fraction, by 0.046 per +0.1 (p = 0.02; ρ = −0.29), and by 0.049 within haplotype compositions (p = 0.09). Within compositions, the fraction in arms decreased by 0.060 per +0.1 (p = 0.004). Because large genomes were also repeat-rich (ρ = 0.60), these factors (repeat richness and genome size) could not be separated, and the largest genomes, such as barley, sunflower, and *Capsicum chinense*, largely fell below their predicted values (Fig. 6A). Below a repeat fraction of 0.6, 2n AABB genomes exceeded the prediction (species medians +0.20 for 2n AABB vs +0.02 for heterozygous diploids 2n AB; p = 0.08), as expected from their T2T chromosomes without reads of 100 kb or more (Fig. 4).

**Fig. 6.**
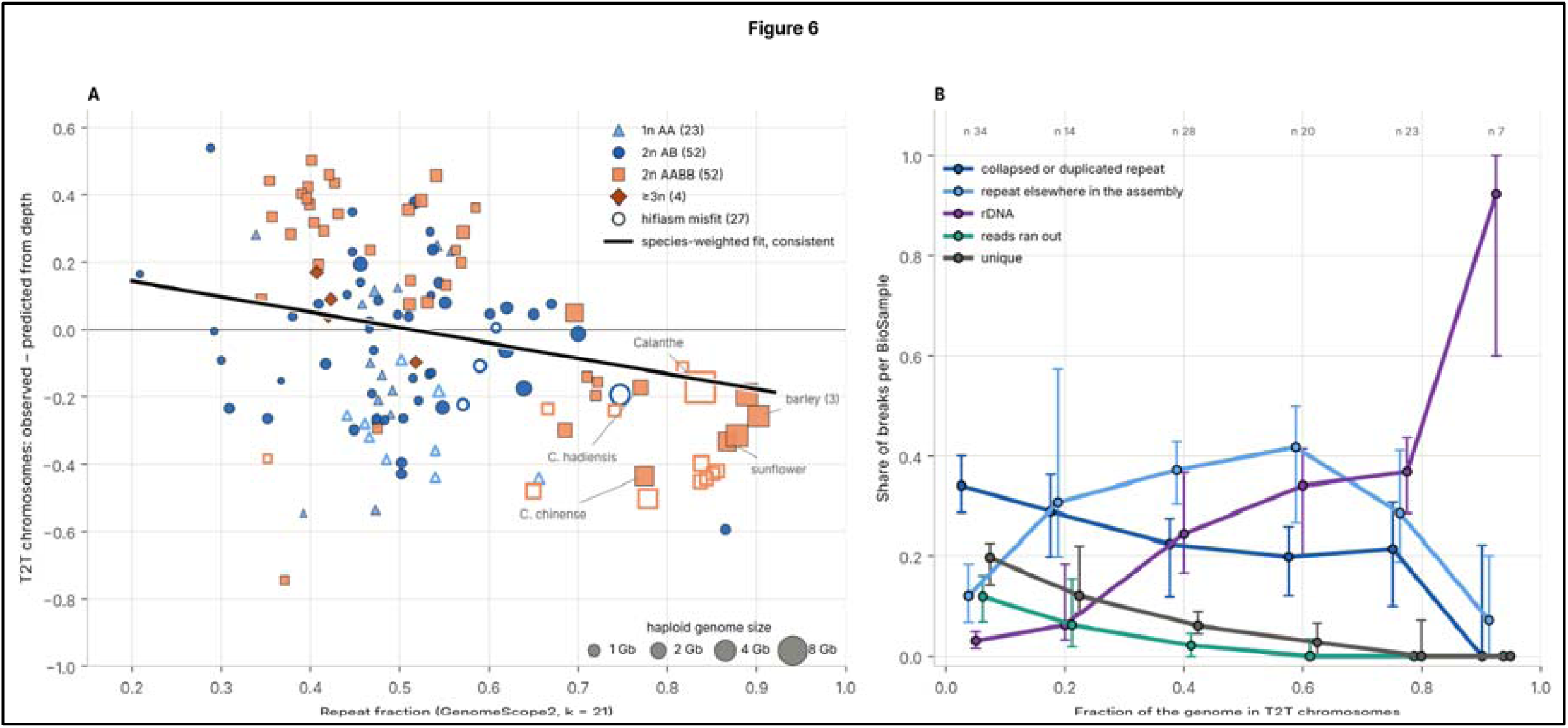
Large, repeat-rich genomes are harder; assemblies stop at long repeats. (A) Fraction of the genome in T2T chromosomes obtained minus that predicted based on Q20 depth per haplotype in 30–100 kb reads and in reads ≥100 kb (species-weighted fractional-logit model of 104 BioSamples, 61 species), against repeat fraction (GenomeScope2, k = 21), modelled for 131 R10-chemistry BioSamples (82 species). Assembler modelling misfits were 11% of the BioSamples with a repeat fraction below 0.5 and 58% of those above 0.8. (B) Sequence found at the non-telomeric ends of contigs ≥1 Mb (terminal 50 kb), as the share of each BioSample’s ends, classified in five types, against its fraction of the genome in T2T chromosomes, for the 126 BioSamples with at least five such ends (79 species): collapsed or duplicated repeat (read k-mer copy ratio ≥2, satellite or short tandem repeat), repeat present elsewhere in the assembly, rDNA (45S or 5S), reads ran out (copy ratio ≤0.35) and unique sequence. The share of each BioSample, by haplotype composition, is in Fig. S5.

hifiasm’s coverage model misfitted mostly in repeat-rich genomes: in 11% of BioSamples with a repeat fraction below 0.5, against 58% above 0.8 (Fig. 6A). In a species-weighted logistic model, each +0.1 of repeat fraction nearly doubled the odds of a misfit (odds ratio 1.9, p = 0.005), whereas Q20 coverage did not change them once repeats were included (0.93 per doubling, p = 0.82). Genomes called homozygous misfitted most often (10 of 23 1n AA BioSamples, against 12 of 52 2n AABB and 5 of 52 2n AB). As presented before (see completeness subsection), reassembling the misfits with --hom-cov set to the read coverage, or the nine 1n AA misfits without purging (-l0), did not recover them (median change 0.00 in both fractions; Fig. S2E).

We profiled the terminal 50 kb of every non-telomeric end of a contig at least 1 Mb long to identify the sequences at which they ended: 36,633 ends across 131 BioSamples, with a median of 42 per BioSample (Fig. 6B, which shows the 126 BioSamples with at least five ends). As assemblies approached whole chromosomes, they broke less often and at different sequences. BioSamples with less than 0.1 of the genome in T2T chromosomes had a median of 173 ends per Gb, about a third of them in unique sequence or where the reads ran out (medians 0.20 and 0.12), and 18 of these 34 BioSamples were hifiasm misfits. In BioSamples with 0.1–0.85 of the genome in T2T chromosomes, ends lay mostly in repeats: either repeats present elsewhere in the assembly (bin medians 0.29–0.42) or collapsed or tandem repeats (0.20–0.29). Their number fell from 162 to 12 per Gb. The seven BioSamples above 0.85 had four ends per Gb, and 0.92 of those ends lay in rDNA arrays. Across BioSamples, the rDNA share rose with the fraction of the genome in T2T chromosomes (ρ = 0.70), while the shares of unique sequence and reads that ran out fell (ρ = −0.57 and −0.63). Within each haplotype composition, the rDNA share rose by about 0.06 for every additional 0.1 of the genome in T2T chromosomes (1n AA, 2n AB, and 2n AABB alike; ρ = 0.64–0.72). The shares of unique sequence and reads that ran out fell (ρ = −0.36 to −0.75), while the share of collapsed or duplicated repeats fell in 2n AB and 2n AABB genomes, but not in 1n AA genomes (BioSamples with a consistent hifiasm model; Fig. S5). The six 2n AABB genomes without arms (Fig. 4A) broke 160–600 times per Gb, with up to a third of breaks where the reads ran out (0.10–0.37), consistent with their low Q20+ coverage. In the nine Fig. 5 libraries, the 25 kb cap broke whole chromosomes of the uncapped assembly at 439 places: 39% in collapsed or tandem repeats, 36% in repeats present elsewhere in the assembly—the sequences where assemblies of intermediate contiguity stop—and 7% in rDNA.

## Discussion

### Plant Q20+ reads are recent, and public data need checking before reuse

Although ONT chemistry capable of producing Q20+ reads has been available through early access since 2021 and generally since 2023 (R10.4.1 flow cells with Kit 14; R9 chemistry was discontinued in 2024) (Oxford Nanopore Technologies 2021 Sept 23; Oxford Nanopore Technologies 2022 Dec 7; Oxford Nanopore Technologies 2024), Q20+ plant data lagged commercial release by about three years, becoming common in public data repositories only recently. Of the BioSamples first released in 2026, 22% had most of their bases in Q20+ reads, compared with 6% in 2025. However, only 191 of 3,163 BioSamples reached 20-fold Q20 depth per haploid genome (Fig. 1). Most plant ONT data therefore had too few Q20+ reads for hifiasm, and these R9-chemistry libraries did not produce complete hifiasm assemblies at any depth (Fig. 2). Read lengths have not increased alongside accuracy: the median mean read length of libraries without signs of size selection remained 6–15 kb (Fig. 1C). Accurate, very long reads (also called ultralong reads) therefore remain largely separate resources, and the depth of long Q20+ reads required for T2T assembly (see below) remains uncommon for plants in public repositories, though it is increasing. Because SRA metadata rarely record the flow cell, kit, or basecaller, our chemistry labels are inferred from read accuracy, and read accuracy should be measured before reusing a public library, as we did here. It would also be preferable to deposit unfiltered reads together with the basecaller version: 241 BioSamples had read-length distributions consistent with size-selection filtering before deposit (Table S1). Large BioProjects also continue to skew some statistics: the third-quarter 2026 decline came from three BioProjects without Q20+ reads. Nevertheless, Q20+ adoption per BioProject continued to rise (Fig. 1A).

### Completeness is set mainly by read accuracy, not by sequencing depth or read length

Assembly completeness behaved as a switch set by chemistry rather than by read quantity or length. The R10-chemistry BioSamples had a median completeness of 97.6% at the lowest Q20+ coverage we sampled, about 11-fold per haplotype, whereas R9-chemistry BioSamples remained incomplete at any depth (Fig. 2A, B). The exceptions, six R9-chemistry BioSamples above 80% completeness, had high per-base quality scores (mean Q28–34) despite few Q20+ reads, consistent with some form of error correction (Table S2). Across R10-chemistry plant BioSamples, the difference between good and excellent completeness, the last 0.4–7.3% of k-mers, depended on read quality and the repeat fraction in the genome, and to a lesser extent on read length (Fig. 2C, D; Fig. S1D). The gain in “last k-mers” from read quality grew from 1% per unit at Q32 to 15% at Q40, so accuracy above Q30 still pays off (Fig. 2C). This suggests that the missing k-mers mostly fell in repeats that the reads were not accurate enough to resolve, rather than in regions the reads did not cover. Part of the read-quality effect may also come from the measurement: less accurate reads carry more recurrent errors, which Merqury counts as k-mers missing from the assembly. Where completeness starts to fall with depth remains unknown, because every BioSample with a consistent hifiasm model had at least 11-fold Q20+ coverage per haplotype (Fig. 2B).

### Depth assembles chromosome arms and long reads join them into T2T chromosomes

Across BioSamples, assembling chromosomal arms was driven mostly by depth in Q20 reads 30–100 kb long. A BioSample had roughly a two-in-three chance of having 80% of its assembly in arms at 20-fold depth in these reads 30–100 kb long (Fig. 3A, B). Plant T2T chromosomes required about twice the depth of 30–100 kb reads; at around 40-fold depth, there was a 60% chance that half the genome was in T2T chromosomes. These depths are achievable with standard DNA extraction and library preparation, without ultra-long protocols: standard libraries have a read N50 of about 30 kb, compared with more than 100 kb for ultra-long protocols, which require up to 40 times more DNA (Jain et al. 2018; Cheng et al. 2026).

However, although several of the most contiguous assemblies had less than 1-fold depth in reads ≥100 kb, five of the six platinum assemblies, defined as 90% T2T chromosome content, had more than 10-fold depth in these reads (Fig. 3C, D). These results agree with the only comparison we found: in a human genome, ultra-long instead of standard reads raised the T2T chromosomes assembled by hifiasm from 22 to 33 of 46, whereas ultra-long reads at 33-fold were not enough for tomato (Cheng et al. 2026). Because depth and read length vary together across BioSamples, the “read-length capping” experiments provide stronger evidence for this effect and the differences between species. At constant depth and accuracy, splitting the longest reads reduced the fraction of the genome on T2T chromosomes by a median of ∼10% with a 100 kb cap and ∼38% with a 25 kb cap, while chromosome arms changed little (Fig. 5A, B), partly because one break inside a T2T chromosome leaves two arms. Thus, reads ≥100 kb contributed directly to T2T chromosomes, rather than merely indicating deeper or higher-quality libraries. Furthermore, T2T content declined gradually rather than showing a sharp drop at shorter-length caps. In plant chromosomes, repeat-content arrays range from hundreds of kilobases to tens of megabases (Naish et al. 2021; Navrátilová et al. 2022; Chen et al. 2023; Liu et al. 2025), so a likely explanation is that the repeats where assemblies break vary widely in length, so allowing longer ONT reads leads to spanning more repeat “types”. Two observations in our results further support this explanation: (i) breaks created by applying the “25 kb cap” within T2T chromosomes fell within the same collapsed, tandem and dispersed repeats where assemblies of intermediate contiguity stop (Fig. 6B); and (ii) halving, which produces shorter pieces than an equal split at the same cap, cost more T2T chromosomes in two of the three libraries split both ways. This suggests that piece length matters, not just the amount of depth removed.

Expressed as depth, the “read-length capping” experiments yielded an approximate rate for libraries with any read-length distribution, at least among assemblies that are already highly contiguous: for each 10-fold reduction in Q20 depth per haplotype from reads longer than the cap, a median of 0.09 of the genome was lost in T2T chromosomes but only 0.01 in arms (Fig. 5C, D). This rate is approximate because the depth removed did not account for all differences between libraries at the same cap, though the effect was negative in 14 of the 15 runs. We are not aware of another controlled test of read length at constant ONT depth for hifiasm.

### Haplotype composition sets what long reads are needed for

In heterozygous diploid genomes (hybrid-haplotype genomes; 2n AB), depth began adding T2T chromosomes in the 60–70 kb bin (Fig. 4E, F). Reads of at least 100 kb mattered mainly in heterozygous diploids: at 10-fold depth in these reads, the fraction of the assembly in arms rose from 53% to 90% in 2n AB genomes, and the fraction in T2T chromosomes rose from 27% to 70%. By contrast, 2n AABB genomes reached T2T chromosomes through depth in 30–100 kb reads (Fig. 4). One explanation is that only long reads link heterozygous sites across long homozygous or repetitive stretches. Shorter reads therefore leave the haplotypes of a heterozygous chromosome in pieces, whereas the copies in a 2n AABB genome, such as the subgenomes of an allopolyploid, differ along their full length and can be separated with shorter reads. Hifiasm phases ONT reads by linking each heterozygous site to nearby sites, and its ONT-only assemblies are only partially phased (Cheng et al. 2026).

The cap experiment qualifies this explanation. 2n AABB genomes lost T2T chromosomes as quickly as heterozygous genomes when long reads were split, even though splitting raised their depth in 30–100 kb reads (Fig. 5C), showing that, when available, hifiasm uses long reads to join arms in both genome compositions. Across BioSamples, 2n AABB genomes, unlike heterozygous ones, also reached T2T chromosomes without such reads, and those with a repeat fraction below 0.6 tended to exceed the T2T fraction predicted from their depth (Fig. 6A). However, teff provides 15 of the 40 2n AABB genomes, and the class also includes large, repeat-rich diploids, such as barley and sunflower, whose duplicated sequence mimics heterozygosity (Fig. 6A), so this difference may not reflect allopolyploidy only. 1n AA genomes, like 2n AABB ones, gained T2T chromosomes through depth in 30–100 kb reads (from 45% to 61% above 25-fold), but not from reads of 100 kb or more (Fig. 4C, D), yet the single 1n AA library in the cap experiment lost the most T2T chromosomes when its long reads were split (Fig. 5A, C). However, there were few such genomes (13 BioSamples from 8 species with a consistent hifiasm model), and nearly half of all BioSamples called 1n AA were misfits.

### Genome repeats set how far a plant assembly gets and where it stops

At equal depth, repeat-rich genomes assembled into fewer T2T chromosomes and arms at about 0.05 of the genome fewer for every +0.1 in repeat fraction. Because larger genomes were also richer in repeats, we could not separate the effects of repeat content and genome size in our panel (Fig. 6A). Biological genomic complexity therefore has two effects: it reduces what a given depth can achieve, and it reduces the depth per haplotype obtained per flow cell, which varies within a defined range. This effect is probably underestimated, as only eight BioSamples (six species) had genomes larger than 3 Gb, and none represented the largest plant genomes, such as those of wheat, onion, or pines.

The sequences found at non-telomeric contig ends changed as assemblies improved (Fig. 6B). Poor assemblies broke frequently, and many contig ends fell in unique sequence or where reads ran out, pointing to missing data or failed coverage models rather than features of the genome itself. Of the 34 BioSamples with less than 10% of the genome in T2T chromosomes, 18 were misfits; the six 2n AABB genomes without arms also had the lowest Q20+ coverage across that haplotype composition from k-mer spectra. Assemblies with intermediate contiguity stopped mostly at repeats, including collapsed and tandem repeats or repeats found elsewhere in the assembly; breaks caused by capping reads at 25 kb fell into the same classes. In the most complete assemblies, nearly all remaining ends lay in rDNA arrays, and the rDNA share rose with contiguity in every haplotype composition from k-mer spectra (Fig. S5). Because plant rDNA arrays can span megabases of near-identical units (Chen et al. 2023; Fultz et al. 2023), they are the last barrier to complete plant chromosomes from standard Q20+ reads, as they were for the human T2T genome (Nurk et al. 2022). In plants, these arrays were missing from the Arabidopsis Col-CEN assembly (Naish et al. 2021; Fultz et al. 2023) and remain among the last gaps in near-complete genomes (Navrátilová et al. 2022; Wang et al. 2024). Resolving them will likely require reads that span entire arrays or dedicated methods (Nurk et al. 2022; Fultz et al. 2023); the few plant genomes with complete rDNA arrays were assembled using deep ultra-long reads (Chen et al. 2023; Hu et al. 2025; Liu et al. 2025).

### The assembler’s coverage model marks most failures

In one in five R10-chemistry BioSamples (27 of 131), with otherwise high-quality data, hifiasm’s coverage model did not fit the reads. As a result, 14 were nearly unassembled, while the others showed signs of mixed haplotypes (Fig. S2). The misfit increased with repeat fraction, independently of coverage (Fig. 6A), and was most common in genomes hifiasm called homozygous (10 of 23 1n AA BioSamples). This suggests that the k-mer model fails when repeats or homozygosity obscure a clear single-copy peak (Fig. S2A–C). Manually setting coverage or disabling purging for genomes called homozygous did not recover these assemblies (Fig. S2E), indicating that the misfit marks genomes and reads that hifiasm cannot yet model, rather than a wrong parameter; future versions of the assembler may handle them. In the meantime, comparing hifiasm’s homozygous peak with the expected read coverage after its first stage can flag these genomes; other assemblers, such as Verkko (Rautiainen et al. 2023), can also be used, although with standard ONT reads alone, Verkko assembled far fewer T2T chromosomes than hifiasm (Cheng et al. 2026).

### Limitations in our analyses

Apart from the cap experiments, the dataset was limited by the material available in public repositories for angiosperms, which remains biased. Public libraries differ in species, DNA extraction, basecaller, and purpose in ways we could not record. This reflects incomplete metadata rather than missing data: SRA and ENA records rarely state the flow cell, sequencing kit, basecaller and model, DNA extraction or size-selection protocol, whether reads were filtered, trimmed or error-corrected before deposit, or the ploidy and breeding system of the plant sampled. We therefore had to infer chemistry from read accuracy, size selection from read-length distributions, and haplotype composition from k-mer spectra (Methods), and to exclude pre-corrected reads that were not labelled as such. Reuse of public long-read data would benefit from making these fields mandatory at submission and recording them with community metadata standards and ontology terms rather than free text, as metadata brokering platforms such as COPO already support (Shaw et al. 2020). Read depths in bins above 80 kb were too correlated to determine whether reads of 200 kb add more than reads of 100 kb (Fig. S4). Species weighting counts each species once, but some groups are small (13 1n AA BioSamples from 8 species), and teff accounts for 15 of the 40 2n AABB genomes with a consistent hifiasm model. The cap experiment used 12 libraries selected for high contiguity, so it measures what is lost from good assemblies rather than what long reads might add to poor ones; caps above 150 kb could not be tested. This is not a benchmark of assemblers for plant genomes, since these tools may improve faster than ONT library preparation and sequencing limitations. All assemblies used one assembler, hifiasm, with default parameters, so conclusions about the coverage model, and possibly haplotype composition, may differ with other assemblers (Rautiainen et al. 2023; Cheng et al. 2026). Finally, the fraction of the genome in T2T chromosomes measures the share of an assembly represented by such chromosomes, not the number of chromosomes assembled or their correctness, as we found this number to be inaccurate except for the most common crops. Table S2 lists the number of T2T chromosomes per assembly, which we did not compare with karyotypes or validate structurally.

### Conclusions

When planning a T2T plant assembly with ONT Q20+ reads, these results provide rules of thumb for plant genomes up to a few gigabases. First, complete assemblies require Q20+ reads, and higher accuracy helps recover the last missing k-mers. Second, aim for about 20–25-fold Q20 coverage per haplotype with reads 30–100 kb long. This captures most chromosome arms and gives roughly an even chance of recovering half the genome in T2T chromosomes. Third, add about 10-fold Q20 coverage per haplotype in reads 100 kb or longer, especially for heterozygous diploids; across BioSamples, other haplotype compositions from k-mer spectra gained mainly from greater depth, but all lost T2T chromosomes when their long reads were split. Fourth, retain the longest reads: in already contiguous assemblies, splitting every 10-fold of their depth into shorter reads cost about 0.09 of the genome in T2T chromosomes. Fifth, check hifiasm’s coverage model after its first stage, especially for repeat-rich and apparently homozygous genomes, and expect large, repeat-rich genomes to assemble less of the genome into T2T chromosomes at a given depth. The remaining gaps in near-complete assemblies lie mostly in rDNA arrays, which these libraries did not resolve. Looking ahead, for pangenome projects that need many accessions per species, these rules suggest that smaller plant genomes can already be assembled largely telomere to telomere from standard Q20+ ONT libraries, whereas larger, repeat-rich genomes will need more depth in long, accurate reads; simulating reads of controlled depth and length from existing T2T assemblies of large genomes could estimate how much more.

## Methods

### Screening public plant ONT data

We searched the NCBI SRA for flowering plant ONT runs (query txid3398[Organism:exp]; filters Source = DNA, Platform = Oxford Nanopore, File type = fastq) and exported the RunInfo table on July 2026 and again on October 2026 (to collect the third quarter of 2026). Runs with at least 1 Gb (6,659) were characterised without a full download: up to the first 10 GiB of each FASTQ was retrieved from ENA, complete records were randomly subsampled to about 1 GiB, the subset was summarised with NanoStat 1.6.0 (De Coster et al. 2018), and the statistics were projected to the whole run with the ENA read and base counts (Table S1). The screen was completed for 5,321 runs from 3,163 BioSamples (996 species) released between September 2017 and September 2026; the remaining runs (∼220) could not be retrieved or failed NanoStat.

A Q20+ read has a mean quality above 20 (NanoStat, from base error probabilities), and the Q20 fraction is the share of bases in Q20+ reads. Runs were concatenated per BioSample, and each BioSample was dated by its first released run. Haploid genome size came from the NCBI reference assembly of the species or, failing that, from GoaT (Challis et al. 2023). Q20 depth per haploid genome is Q20+ bases divided by haploid genome size. 241 BioSamples with a narrow read-length distribution in any run (coefficient of variation below 0.5 and median read length at least 0.75 times the read N50), were labelled as consistent with length filtering or size selection before depositing, and left out of Fig. 1C. Per-BioSample metrics are in Table S1.

### Assembling public libraries

Libraries were chosen from the screen if they had at least 10 Gb of Q20+ reads, a mean read length above 40 kb, or came from polyploid or heterozygous species sequenced in 2025–2026, along with about 20 randomly selected libraries from 2025–2026. They were downloaded in full from ENA. Runs of a BioSample were concatenated. Read statistics were derived from the full FASTQ: mean read length, mean read quality (arithmetic mean of base Phred scores), and bases in reads of at least L kb with an arithmetic mean Phred of at least 20, a more lenient criterion than the NanoStat definition used in the screen. Each library was assembled with hifiasm 0.25.0-r726 (Cheng et al. 2021; Cheng et al. 2026) (--ont, default parameters) and again with --dual-scaf, and the two haplotypes were analysed together. Results are reported per BioSample. When runs from the same BioSample were assembled separately, we retained the run with the highest fraction of the genome in T2T chromosomes, leaving 221 BioSamples across 138 species. A BioSample was classified as R10 chemistry if at least 4% of its bases were in Q20+ reads (NanoStat), and as R9 otherwise; observed shares were either 0–2.5% or 4.7–98%. Per-BioSample results are provided in Table S2.

The 27 misfits were reassembled with --hom-cov set to read coverage; the nine labelled 1n AA were also reassembled with -l0 (no purging of duplicated haplotigs). Changes reflect the rerun minus the default assembly (Fig. S2E). In 167 assemblies, --dual-scaf was compared with the default assembly (Fig. S2F).

### Genome size, coverage and haplotype composition

Haploid genome size was taken from a published assembly of the species (186 BioSamples), otherwise from our k-mer spectrum (15) or from GoaT database values (20), never from our own assembly (Table S2). Q20+ coverage per haplotype is Q20+ bases over haploid genome size, halved when hifiasm called a heterozygous k-mer peak. GenomeScope2 (Ranallo-Benavidez et al. 2020) (k = 21, ploidy 2) gave heterozygosity and repeat fraction. The hifiasm coverage model was labelled consistent when its homozygous k-mer peak was 0.65–1.3 times the read coverage (FASTQ bases divided by first-haplotype size), and a misfit otherwise. If no heterozygous hifiasm peak was present, genomes were classified as homozygous diploid 1n AA when GenomeScope2 heterozygosity was below 3%, and as 2n AABB otherwise. They were classified as ≥3n when the k-mer spectrum had three or more peaks, and as heterozygous diploid 2n AB otherwise. These labels describe k-mer spectra, not ploidy: 2n AABB includes homozygous genomes with two diverged copies of much of the genome, such as allopolyploid subgenomes or old duplications, as in barley and sunflower. Because the labels are based on each library’s k-mers, they can differ from the species’ ploidy and between libraries. Six BioSamples without hifiasm peak statistics were classified using the literature or sister libraries and are not included in any model.

### Completeness

Completeness was measured with Merqury 1.3 (Rhie et al. 2020) on both haplotypes against the homopolymer-compressed 21-mers of all reads (Meryl 1.4). “Missing k-mers” are 100% minus completeness. Species were the unit of analysis. Models were weighted by the inverse number of BioSamples per species; correlations are Spearman’s ρ, and hifiasm misfits were never fitted. Trend lines in Fig. 2A, B are unweighted least-squares fits for each chemistry, with a second-degree term retained only when it reduced the AIC by more than 2. Missing k-mers in the 104 R10-chemistry BioSamples with a consistent model were modelled using weighted least squares on log10(missing k-mers), with log2 Q20+ coverage per haplotype, mean read quality, mean read quality squared, and repeat fraction as predictors. The read-quality effect is reported per unit at Q32, Q36, and Q40. Read length was tested by adding log2 mean read length (Fig. S1D), and composition was tested using a composition × repeat interaction (Fig. S1C).

### Telomeres and contiguity

Telomeres were identified (telomere_classify.py) when an end was considered telomeric if its terminal 5 kb contained at least five motif copies, including a tandem run of three and a copy within 1 kb of the end, with repeats facing outward (collect_telomere_ends.py). A T2T chromosome has two telomeric ends, while a chromosome arm has at least one; therefore, T2T chromosomes are counted as arms. The fractions of the genome in T2T chromosomes and in arms represent the shares of assembly bases (both haplotypes) in those sequences. Gold and platinum thresholds are 0.9 and 0.95 for arms, and 0.75 and 0.9 for T2T chromosomes.

### Depth by read length and contiguity modelling

Q20 depth per haplotype in reads ≥L kb (L = 10–200 kb) is calculated as the number of bases in those reads with an arithmetic mean Phred score of at least 20, divided by haploid genome size and halved for a heterozygous hifiasm peak. A band (e.g., 30–100 kb) is the difference between two cut-offs. Contiguity was modelled in the 104 R10-chemistry BioSamples using a consistent hifiasm model, with species as weights. Fig. 3 curves show fractional-logit models (binomial GLM, logit link) of each fraction against log2 depth, for all BioSamples and by haplotype composition, except ≥3n, for which there were too few samples. The probability of reaching a level (arms ≥0.8, T2T chromosomes ≥0.5) was estimated using a species-weighted logistic regression on log2 depth. Fig. 4A, C split each composition at 25-fold depth in 30–100 kb reads (all 100 BioSamples across the three main compositions), while Fig. 4B, D split them at 10-fold depth in reads ≥100 kb, among the 46 BioSamples with at least 30-fold depth in reads ≥30 kb. The read length at equal depth (Fig. 4E, F; Figs. S3, S4) was estimated for each read-length bin in two steps: first, a fractional-logit model of the fraction against log2 depth in all other reads ≥10 kb; then, a weighted least-squares regression of its residual against log2 depth in the bin (with 0.5 added to depths and HC0 standard errors). The slope represents the change per doubling of depth in the bin.

### Read-length cap experiments

Twelve R10-chemistry libraries with a consistent hifiasm model and at least 0.8 of the genome in T2T chromosomes were split using progressively lower read-length caps (Additional file 2, section S4). In the equal-split experiment (nine libraries spanning the three haplotype compositions from k-mer spectra, eight with a tail of reads ≥100 kb and one teff library without one), each read longer than the cap was divided into ⌈length / cap⌉ equal pieces. In the halving experiment (six libraries selected for their assembly statistics and moderate genome size, three of which were also in the first experiment), each read was divided into 2^k equal pieces, where k was the smallest value that brought every piece below the cap; this process started from the original reads at each cap. Both methods retain every base and produce pieces longer than half the cap. Capped and uncapped libraries were assembled with hifiasm --ont and scored as above. Fractions at each cap were divided by the total length of the uncapped assembly from the same run, and changes are reported as capped minus uncapped. The depth removed is the original Q20 depth per haplotype in reads longer than the cap, interpolated log-linearly between cut-offs. Lines in Fig. 5 show least-squares fits for each haplotype composition from k-mer spectra; since caps within a run are not independent, significance is assessed using a two-sided sign test on the 15 per-run slopes.

### Genome complexity and contig ends

The expected fraction in T2T chromosomes was estimated using a species-weighted fractional-logit model of log2 depth in 30–100 kb reads and reads ≥100 kb (with 0.5 added). The model was fitted to the 104 consistent BioSamples, then applied to all 131. The observed-minus-expected difference was regressed on repeat fraction alone, and then with genome size and haplotype composition (weighted least squares, HC0 errors). Compositions below a repeat fraction of 0.6 were compared using species medians (Mann–Whitney test), and misfit was modelled with species-weighted logistic regression on repeat fraction and log2 Q20+ coverage.

Contig ends are non-telomeric ends of contigs at least 1 Mb long. For the terminal 50 kb of each end, we measured the read k-mer copy ratio using Meryl. This ratio was calculated as the median read count of homopolymer-compressed 21-mers in the last 10 kb divided by the median count in the 10 kb located 100 kb further inward. Tandem repeats were identified with TRF 4.09.1 (Benson 1999), rRNA genes with barrnap 0.9 and other copies in the assembly with minimap2 2.31 (Li 2018) (≥5 kb at ≥90% identity). Each end was assigned to the first applicable category: 45S or 5S rDNA; satellite (≥50% tandem repeat with period ≥100 bp) or short tandem repeat; collapsed repeat (copy ratio ≥2); repeat elsewhere in the assembly; reads ran out (copy ratio ≤0.35); or unique. We calculated shares for each BioSample with at least five ends, then summarised them by median within bins of the fraction in T2T chromosomes, with 95% bootstrap intervals (2,000 resamples), by Spearman’s ρ, and, in Fig. S5, using least-squares fits for each haplotype composition inferred from k-mer spectra. For the equal-split libraries, ends in the 25 kb-cap assembly that fell inside a T2T chromosome in the uncapped assembly (≥200 kb from either end, minimap2) mark the breaks created by the cap.

## Code availability

Analyses used Python 3.13 with pandas, NumPy, SciPy (Virtanen et al. 2020), statsmodels (Seabold and Perktold 2010) and Matplotlib. All analyses, plotting scripts, per-run and per-BioSample tables, and telomere and contig-end tables are available in this public GitHub repository [URL to be added].

## Availability of data and materials

All sequencing data analysed in this study are publicly available; run and BioSample accessions are listed in Tables S1 (screening) and S2 (assembled). All scripts, accession lists, and intermediate tables needed to reproduce the tables and figures are available in the public repository [GitHub URL].

## Competing interests

The authors declare that they have no competing interests.

## Funding

This study was funded by the Biotechnology and Biological Sciences Research Council (BBSRC), part of UK Research and Innovation (UKRI), via Earlham Institute’s Strategic Programme Grant (*Decoding Biodiversity*) BBX011089/1, and its constituent work package BBS/E/ER/230002B (*Genome Enabled Analysis of Diversity to Identify Gene Function, Biosynthetic Pathways, and Variation in Agri/Aquacultural Traits*). This study was also funded by the Biotechnology and Biological Sciences Research Council (BBSRC), part of UK Research and Innovation (UKRI), via the Strategic Programme Grants BBS/E/ER/230001B (*Consequences of somatic genome variation on traits*) and BBS/E/ER/230004A (*Resilient Crops*).

## Acknowledgements

The authors would like to acknowledge the support of the Norwich Bioscience Institutes’ Research Computing team and the Technical Genomics group at the Earlham Institute, funded by UKRI through Core Capability Grant BB/CCG1720/1. We also acknowledge the invaluable support of the Earlham Institute’s research office, management, BDE and support teams, as well as the Norwich Bioscience Institute’s finance and contracts teams.

## Supplementary content

**Table S1 Public angiosperm ONT BioSamples screened.** One row per BioSample (3,163 BioSamples, 996 species, and 5,321 runs), sorted by first release date. Columns include BioProject, species, release date, runs screened, bases, reads, mean read length, bases in Q20+ reads (reads with a NanoStat mean quality >20, projected from a random subset of each run) and their share, chemistry call (R10 if the share is ≥0.04, R9 otherwise), haploid genome size and source, depth and Q20+ depth per haploid genome, and a flag for a narrow read-length distribution consistent with size selection (annotation only).

**Table S2 Assembled BioSamples.** One row per assembled BioSample (221 BioSamples across 138 species), including every value used in Figs. 2–6 and S1–S4: chemistry, read quality and length, bases, haploid genome size and source, depth per haploid genome, hifiasm heterozygous peak and coverage-model fit (consistent or misfit), Q20+ coverage per haplotype, repeat fraction, haplotype composition, first-haplotype size, Merqury completeness, the fractions of the genome in T2T chromosomes and chromosome arms, the number of T2T chromosomes, Q20 depth per haplotype for reads ≥30 kb, 30–100 kb, ≥100 kb, and each read-length bin, plus a flag for each figure and model. Rows are sorted by chemistry (R10 first), then by species. Haplotype composition is inferred per library from k-mer spectra (Methods), so it can differ from the known species’ ploidy and between libraries.

---

**Fig. S1.**
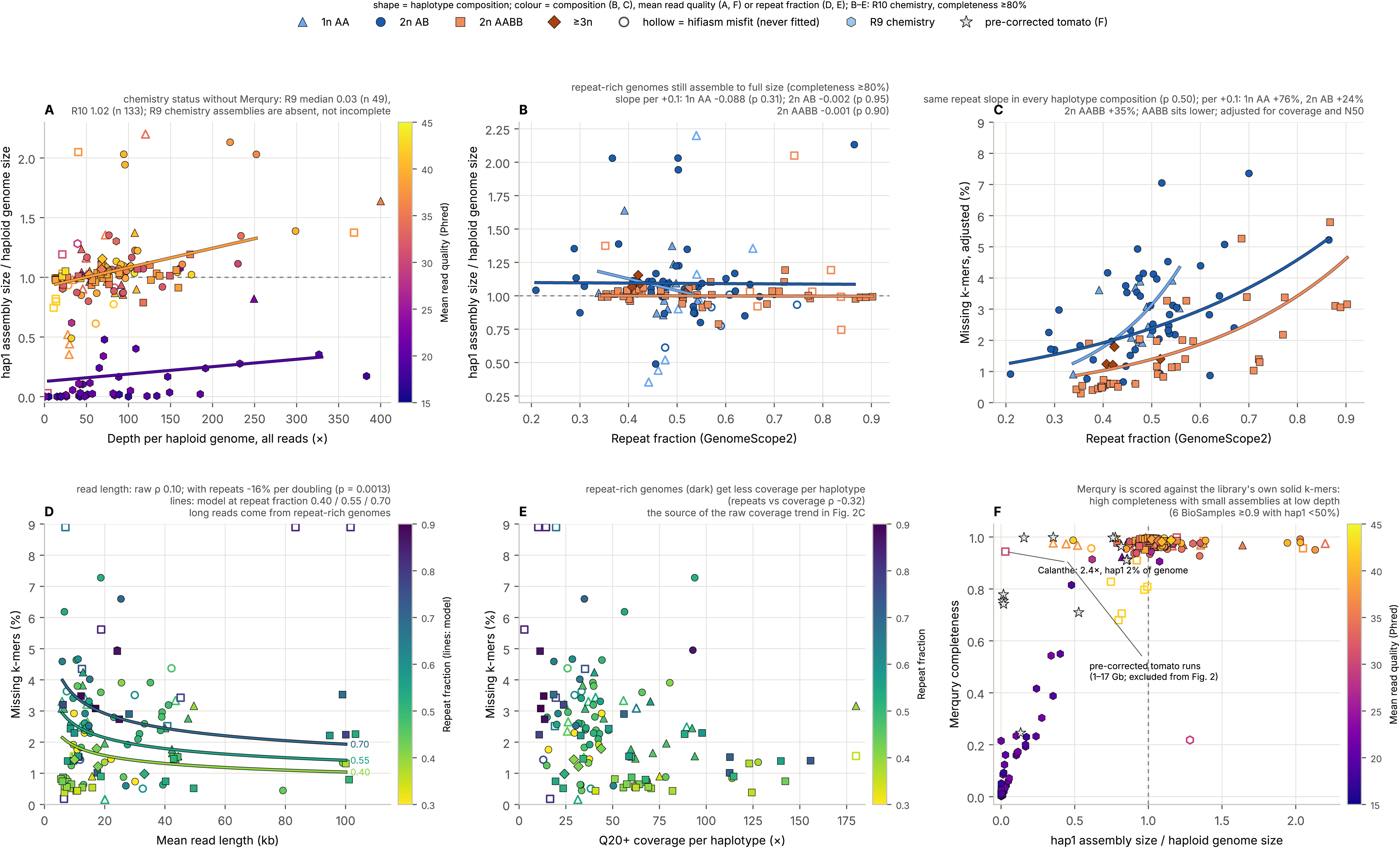
Completeness: assembly size, repeats by haplotype composition, read length, coverage confounding and the Merqury reference. A First-haplotype assembly size/haploid genome size versus depth per haploid genome (all reads), for R9 (hexagons) and R10 chemistry; lines, linear fits. B Same ratio versus repeat fraction (GenomeScope2) for R10 BioSamples with completeness ≥80%; lines, fits by haplotype composition. C Missing k-mers, adjusted for coverage and read N50, versus repeat fraction by haplotype composition; curves, composition × repeat interaction model. D Missing k-mers versus mean read length; curves, model at repeat fractions 0.40, 0.55 and 0.70. E Missing k-mers versus Q20+ coverage per haplotype, coloured by repeat fraction. F Merqury completeness versus first-haplotype size/genome size for all assembled libraries; stars, pre-corrected tomato runs excluded from Fig. 2. Shape indicates haplotype composition; hollow symbols indicate hifiasm coverage-model misfit (not fitted); colour indicates mean read quality (A, F) or repeat fraction (D, E).

**Fig. S2.**
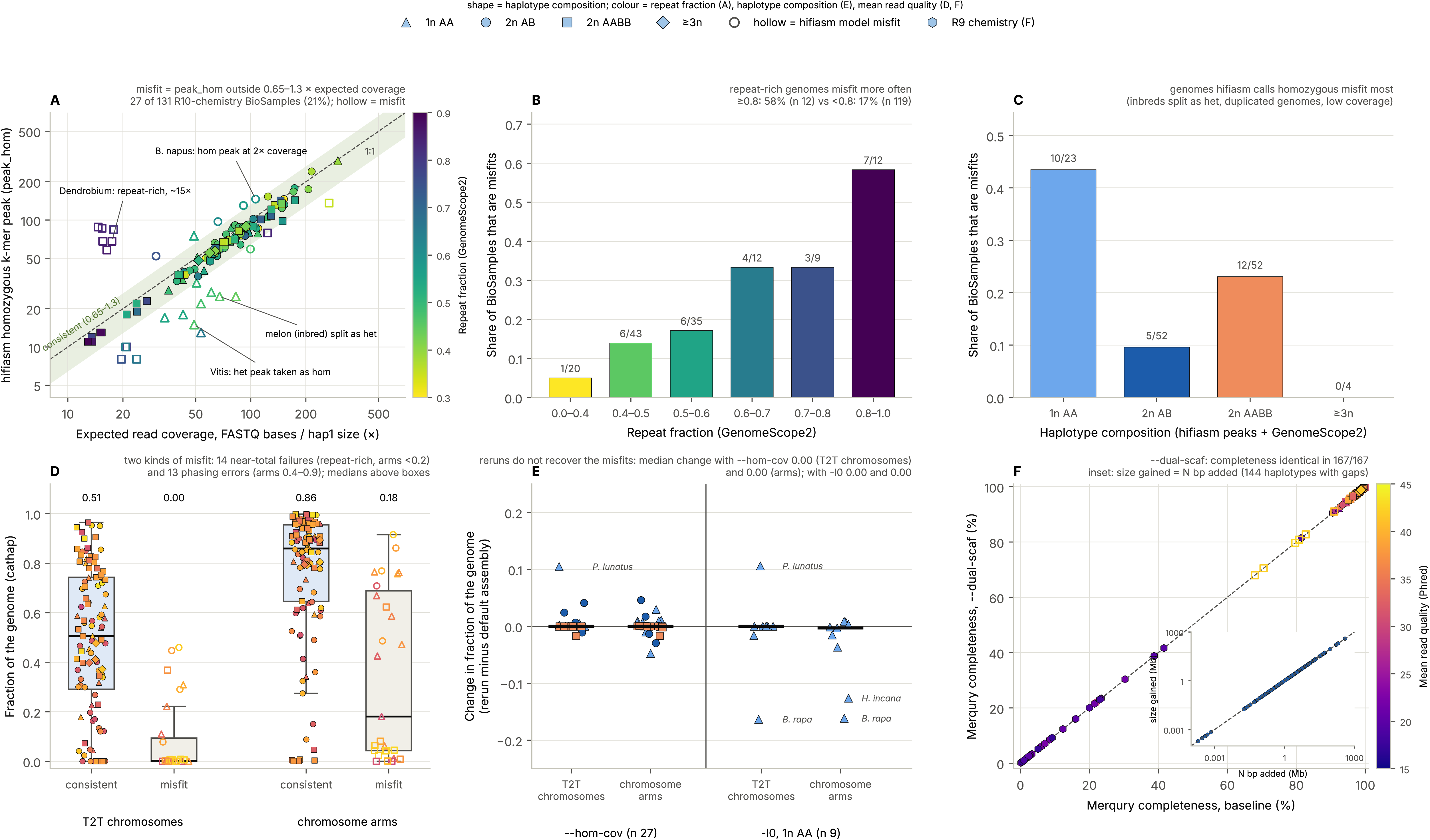
hifiasm coverage-model misfits and --dual-scaf. A Homozygous k-mer peak versus expected read coverage (FASTQ bases/first-haplotype size) in 131 R10 BioSamples; band, consistent (0.65–1.3× coverage); hollow, misfit; colour, repeat fraction. B Misfits by repeat fraction. C Misfits by haplotype composition. D Genome fractions in T2T chromosomes and chromosome arms for consistent and misfit assemblies; numbers, medians. E Changes in these fractions after reassembling 27 misfits with --hom-cov set to read coverage and nine 1n AA misfits without purging (-l0), versus each run’s default assembly; bars, medians; labels, changes ≥0.1. F Merqury completeness with/without --dual-scaf (167 assemblies); inset, size gained versus N bases added. Shape, haplotype composition; colour, mean read quality (D, F) or haplotype composition (E).

**Fig. S3.**
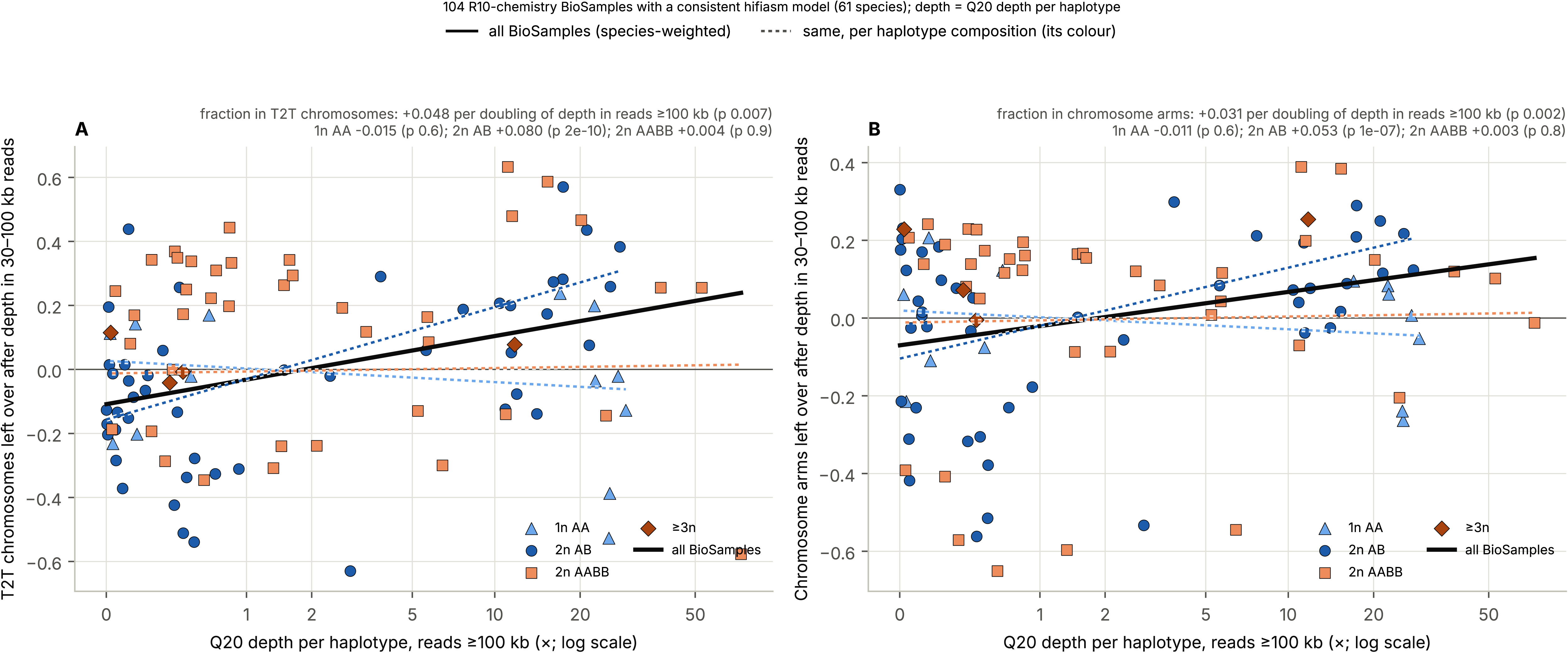
Reads of at least 100 kb add T2T chromosomes and arms after depth in 30–100 kb reads, in 2n AB genomes. A, B Fraction in T2T chromosomes (A) and chromosome arms (B) remaining after a fractional-logit model of 30–100 kb read depth, plotted against depth in reads ≥100 kb (log scale; +0.5). Black, species-weighted fit across BioSamples; dotted, per-haplotype composition. Slopes come from a two-step model: species-weighted fractional-logit regression of fraction on log2 30–100 kb read depth, followed by species-weighted least-squares regression of residuals on log2 depth in reads ≥100 kb, with robust (HC0) standard errors. The same model by read-length bin appears in Fig. 4E, F. Includes 104 R10-chemistry BioSamples with a consistent hifiasm model (61 species). Shape and colour indicate haplotype composition.

**Fig. S4.**
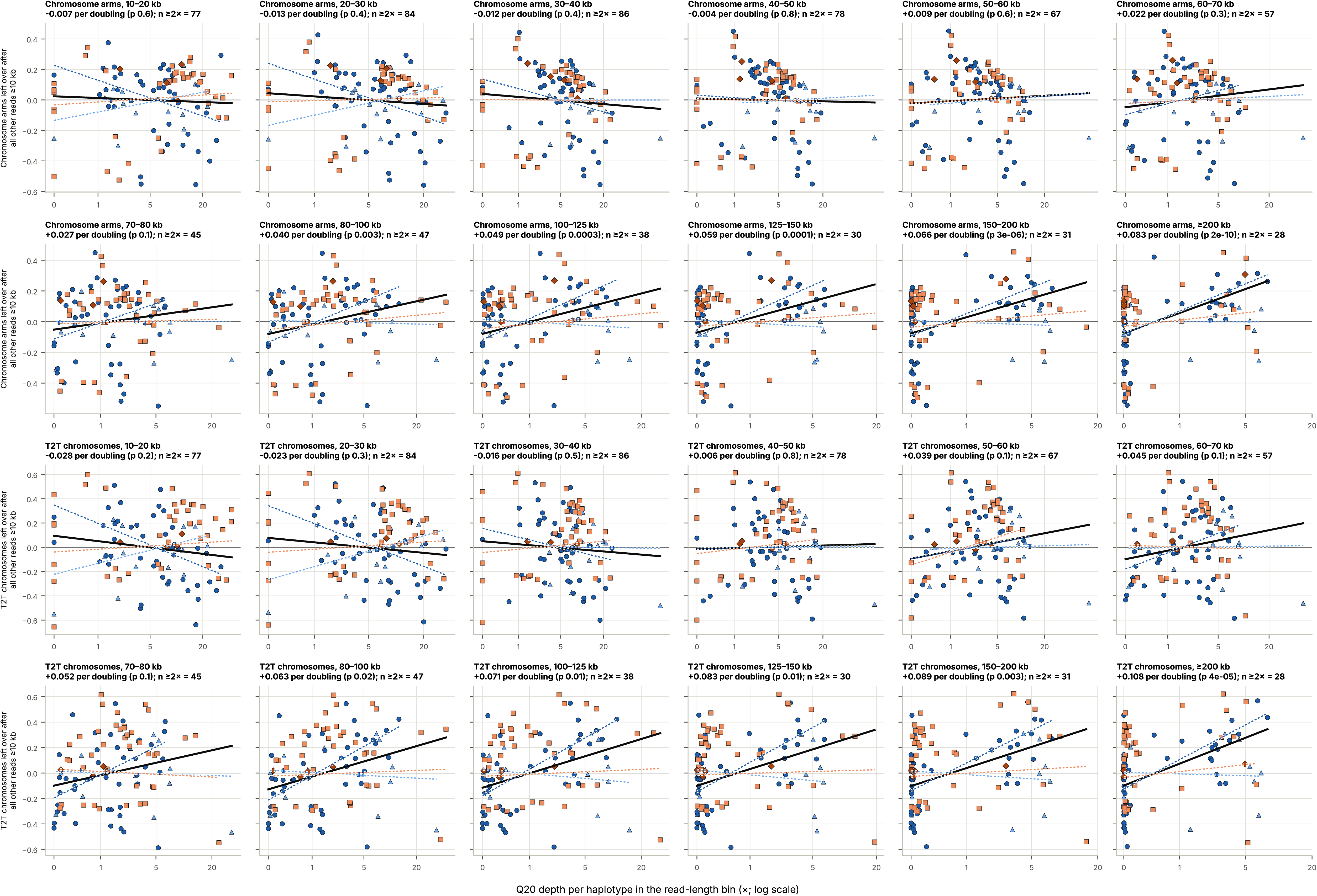
One added-variable plot per read-length bin. Fraction of the genome remaining in chromosome arms (rows 1–2) and T2T chromosomes (rows 3–4) after fitting a fractional-logit model to log2 depth in all other reads ≥10 kb, versus Q20 depth per haplotype in each read-length bin (log scale; 0.5 added), across the 12 bins in Fig. 4E, F (10–20 kb to ≥200 kb). Black line: species-weighted least-squares fit across BioSamples; dotted line: fit by haplotype composition (slope shown in Fig. 4E or F). Panel titles report slope per doubling, p value, and BioSamples with ≥2-fold bin depth. Includes 104 R10-chemistry BioSamples with consistent hifiasm models (61 species). Shape and colour indicate haplotype composition.

**Fig. S5.**
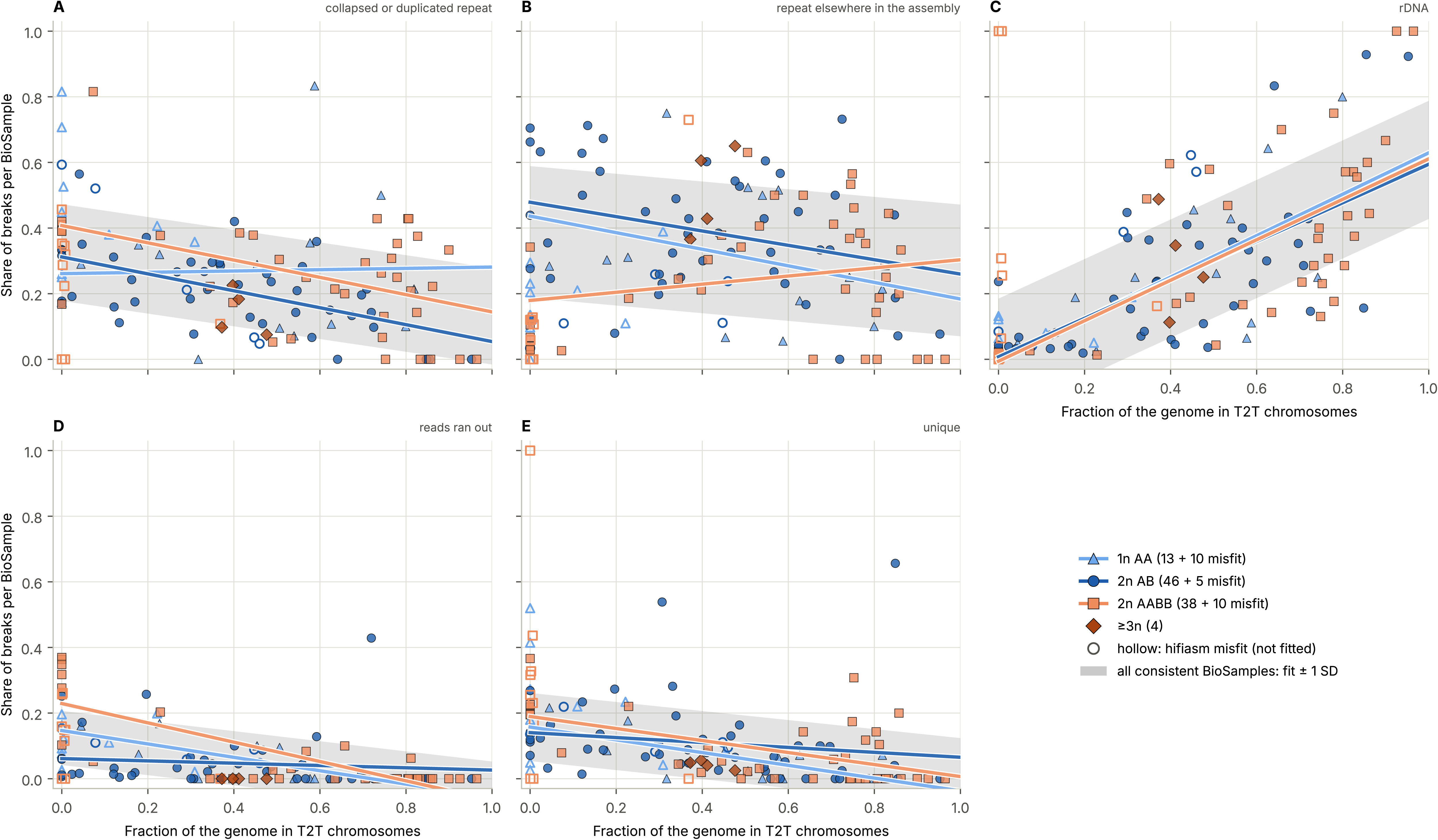
Sequence at contig ends by haplotype composition. Share of each BioSample’s non-telomeric contig ends (≥1 Mb) in collapsed or duplicated repeats (A), repeats found elsewhere in the assembly (B), rDNA (C), regions where the reads ran out (D), and unique sequence (E), plotted against the fraction of the genome in T2T chromosomes for the 126 BioSamples shown in Fig. 6B (79 species). Lines show the least-squares fit for each haplotype composition among BioSamples with a consistent hifiasm model (13 1n AA, 46 2n AB, and 38 2n AABB); shading shows the fit for all 101 Biosamples, ±1 SD of its residuals. Shape and colour indicate haplotype composition (triangle, 1n AA; circle, 2n AB; square, 2n AABB; diamond, ≥3n, not fitted); hollow symbols indicate a hifiasm coverage-model misfit and are not fitted.

## Notes

### Competing Interest Statement

The authors have declared no competing interest.

